# Bimodularity of M18BP1/Knl2 enables evolutionary uncoupling of centromere inheritance and chromosome condensation

**DOI:** 10.64898/2026.12.21.775705

**Authors:** Maximilian W. D. Raas, Shinichiro Komaki, Carlijn Kusse, Jingchao Wu, Berend Snel, Eelco C. Tromer, Geert J. P. L. Kops

## Abstract

Mitotic and meiotic chromosomes are characterized by their iconic X-shape, which is the result of chromosome arm condensation and the formation of the central constriction, located at the centromere. The regulation of both centromere specification and chromosome condensation is unified in the protein M18BP1/Knl2. It is unknown how M18BP1/Knl2 evolved to regulate these essential but diverse processes. Here, we show that across the eukaryotic tree of life, M18BP1/Knl2 recurrently evolved as two separate modules, corresponding to the N- and C-terminal halves of the human protein. We find that the N-terminal module is sufficient for centromere specification, while the C-terminal module is sufficient for condensin II activation. We furthermore identify three conserved small linear sequence motifs in the C-terminal module that form a conserved structural interface with condensin II across eukaryotes and are essential for condensin II activation. Strikingly, several lineages of eukaryotes, including all land plants, uncoupled the two modules into separate genes, which retained their distinct functionalities. Our findings establish M18BP1/Knl2 as a bimodular protein whose architecture has shaped the evolution of centromere identity and chromosome condensation across eukaryotic diversity.

## INTRODUCTION

The faithful segregation of chromosomes into daughter cells is a core task during eukaryotic cell division. In many eukaryotic species, a central step in this process is the reorganisation of chromosomes from their interphase conformation into the iconic X-shaped mitotic and meiotic chromosome.^1–5^ The X-shaped chromosome is defined by densely packed chromosome arms, which encompass most of the genome, and by the primary constriction, which is the location of the centromere and the site where the two sister chromatids are held together. Structural maintenance of chromosomes (SMC) complexes condensin I and condensin II are key orchestrators of chromosome arm condensation.^6–9^ Centromeres are defined by the presence of nucleosomes containing the H3 variant CENP-A/CENH3 (hereafter CENPA, except when we refer to species-specific orthologs with established names).^10–14^ The presence of CENPA-containing nucleosomes at the centromere uniquely facilitates the assembly of the kinetochore, the protein complex connecting the chromosome to the spindle for eventual segregation.^15,16^

Despite their central roles in facilitating the fundamental processes of mitotic chromosome organisation and segregation, centromeres, SMC complexes and kinetochore components have evolved dynamically across eukaryotic diversity. Centromere sequences are highly variable, both within and across species.^17–22^ The kinetochore also undergoes rapid evolution, with both pervasive positive selection and frequent losses of kinetochore components across eukaryotic lineages.^23–31^ Similarly, SMC complexes, and in particular condensin II, are also repeatedly lost.^32^ This evolutionary plasticity extends to the larger-scale chromatin organisation in mitosis, as the classic individualised X-shaped mitotic chromosome architecture is not universal across eukaryotes. In fact, the extensive compaction of chromatin upon entry into mitosis appears absent in some lineages of eukaryotes, such as ciliates and trypanosomes.^33,34^ Conversely, dinoflagellates and diplonemids maintain their chromatin in a condensed state throughout the entire cell cycle.^35–40^ Some lineages within nematodes, insects and angiosperms, are holocentric. In these lineages, kinetochores assemble along the entire chromosome rather than at a single centromere, and mitotic chromosomes lack a primary constriction.^41–43^

M18BP1/Knl2 (hereafter ‘Knl2’, except when we refer to species-specific orthologs with established names) is essential for centromere maintenance as well as for chromosome condensation, placing it at the nexus of mitotic and meiotic chromatin organisation. Knl2 was first described as a subunit of the MIS18 complex, which is responsible for the cell cycle-coupled loading of CENPA onto centromeric chromatin.^44,45^ More recently, Knl2 was identified as a key factor enabling condensin II loading onto chromatin by evicting inhibitory factors from the complex.^46–48^ CENPA loading and condensin II activation are temporally and spatially distinct processes in human cells, where CENP-A loading occurs specifically at centromeres during telophase/early G1,^49–51^ and condensin II activation initiates at mitotic onset.^46^ Knl2 thus unifies into a single protein two distinct molecular processes which are central to facilitate chromosome segregation. Here, we explored the diversity of Knl2 orthologs across the eukaryotic tree of life by leveraging sequenced proteomes sampled across eukaryotic lineages to better understand its evolution in light of this dual functionality. We find that Knl2 evolved as two separate modules, each corresponding to one of its two molecular functions. We verify this experimentally in human cells and in *Arabidopsis thaliana*, where the two modules naturally separated into two genes. Furthermore, we find that condensin II activation by Knl2 is mediated by a series of conserved motifs that form a conserved interface with the condensin II subunit CAPG2.

## RESULTS

### The conserved features of Knl2 are ancestral and co-evolve with functional interactors

To investigate the evolutionary origins and diversification of Knl2 across eukaryotes, we profiled orthologs in a set of 202 proteomes spanning the breadth of eukaryotic diversity leading to the identification of Knl2 orthologs in 68% of the sampled species. While analysing the ortholog sequences, we identified several conserved sequence motifs in addition to the SANTA and SANT domains, which were used as diagnostic for identifying additional Knl2 orthologs in our iterative homology search approach (Figure 1A). These include the previously reported CENP-C-like (Ck) motif,^52^ which, while absent from mammals, is widely conserved in eukaryotic lineages (Figure 1B). We additionally found several occurrences of AT-hook motifs, likely to facilitate binding to AT-rich centromeric DNA. Furthermore, we identified three novel, highly conserved motifs in the C-terminal region of Knl2 orthologs, which we dubbed the ‘BCoil-DDxF’, ‘DxYI’ and ‘DYYFSD’ motifs (Figure 1B). The names of the motifs refer to particularly conserved residues, and the BCoil to a basic (B) coil located N-terminal to the ‘DDxF’ residues.

**Figure 1:**
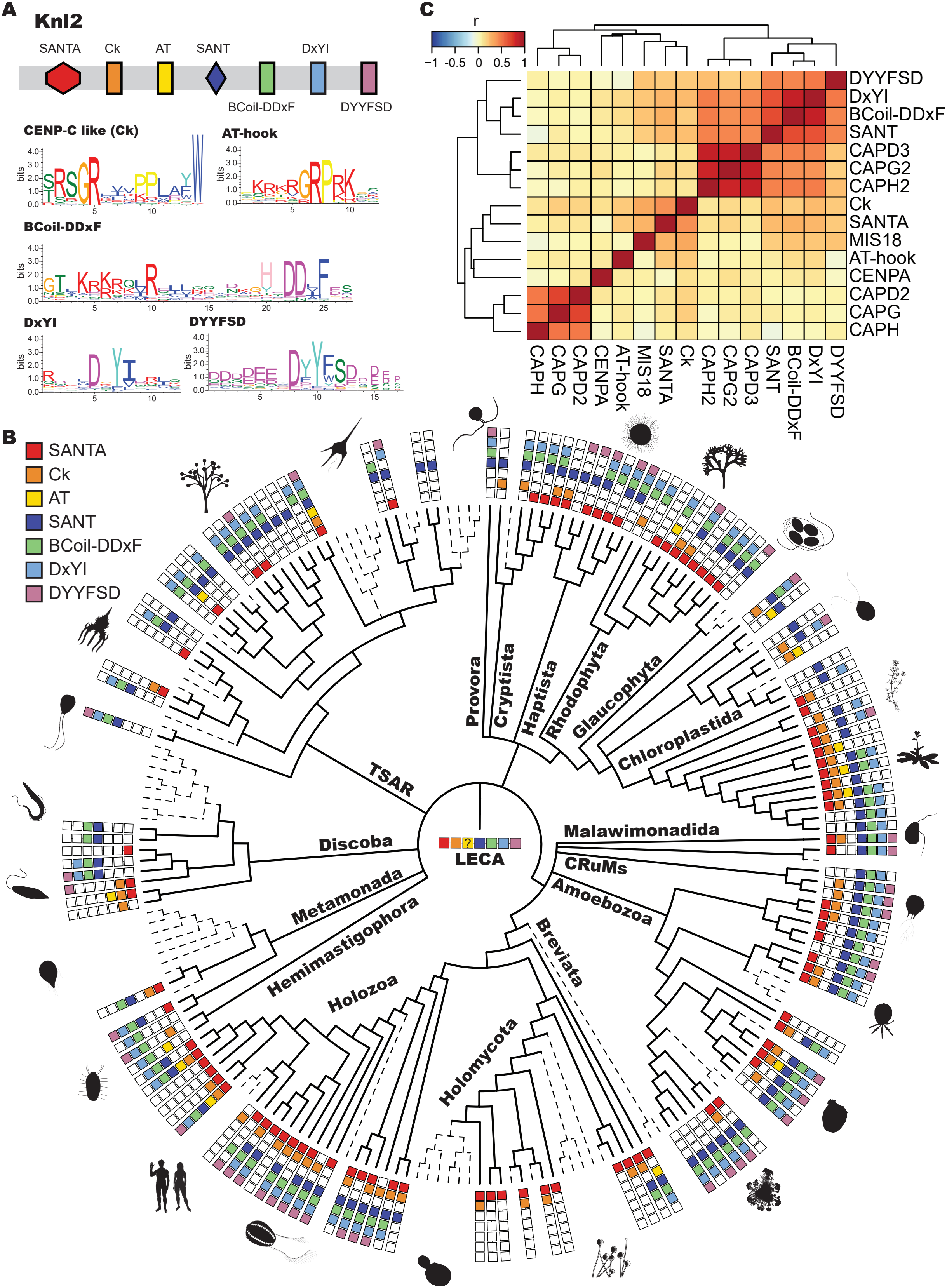
The conserved features of Knl2 are ancestral and co-evolve with functional interactors. **A)** Schematic overview of conserved features found in Knl2 orthologs. Residues are colored in accordance with the standard protein alphabet scheme by MEME-suite.^107^ **B)** Phylogenetic profiling of conserved features of Knl2 across 202 species. White squares indicate absences of features, coloured squares indicate presences as indicated in in-figure legend. Species without a Knl2 ortholog are indicated with white space and dashed lines in the phylogenetic tree. The inferred composition of Knl2 in LECA is shown in the center of the phylogenetic tree, with a question mark indicating the uncertainty on the AT-hook. Representative species silhouettes from Phylopic (https://www.phylopic.org). **C)** Heatmap showing pairwise Pearson’s correlation coefficients (r) as calculated over the presence/absence patterns of the conserved features with Knl2 functional interactors. Dendrograms were clustered on Euclidean distances.

Phylogenetic profiling revealed that all conserved Knl2 features display dynamic conservation patterns, with no single feature present in all orthologs (Figure 1B). Yet all features are present in all major eukaryotic lineages, indicating they are ancestral (i.e., were already present in the last eukaryotic common ancestor (LECA)). A possible exception is the AT-hook, which we could not confidently assign to LECA due to its sparsity in our sampled Knl2 orthologs, its minimal sequence requirements and its low conservation within lineages (Figure 1B). We conclude that Knl2 and its features are ancestral, and absences across extant species, both of Knl2 in its entirety as well as individual features, are the result of recurrent losses.

We next asked whether this dynamic evolution of Knl2 features relates to its dual functionality. Since co-evolution is a strong predictor of co-functionality and vice versa,^53^ we performed a co-evolution correlation analysis. Here, we correlated the presence/absence patterns of Knl2 motifs and domains with their known functional interactors MIS18, CENPA, and condensin I/II across species. Interestingly, we find that the SANTA domain and the Ck motif cluster with MIS18, the AT-hook and CENPA, whereas the BCoil-DDxF, DxYI and DYYFSD motifs co-evolved with condensin II subunits (Figure 1C, Supplementary Figure 1). The sequence in human Knl2 (M18BP1 in human) that is homologous to the BCoil-DDxF motif encompasses the section that was recently reported to interact with CAPG2, and this section is required for its activation.^46,47^ Combined, the three conserved C-terminal motifs may have a conserved role in condensin II activation.

### The conserved Knl2 C-terminal motifs are essential for condensin II activity

Our co-evolutionary analysis pointed to a conserved functional connection between condensin II and Knl2 C-terminal features (Figure 1C). To further investigate this, we generated AlphaFold3 predictions of the structure of the Knl2 orthologs with at least one Knl2 C-terminal feature (SANT, BCoil-DDxF, DxYI and/or DYYFSD), and we co-folded these with corresponding orthologs of CAPG2, the condensin II subunit that Knl2 interacts with in human cells.^46,47^ These structures were then analysed using AlphaBridge to identify high-confidence intermolecular interactions^54^. This showed that the interaction between Knl2 and CAPG2 is predicted to exist across eukaryotes, therefore is likely ancestral (average AlphaBridge score = 0.759, 85% of tested models ≥ 0.7; Supplementary Figure 2). The SANT domain, the BCoil-DDxF and DxYI motifs, but not the DYYFSD motif, are predicted to interact with CAPG2 via conserved interfaces across our set of sampled species, suggesting their ancestral involvement in condensin II binding, and possibly activation (Figure 2A). All motifs are assembled in close proximity on CAPG2 (Figure 2B). The models predict that this proximity is mediated by highly conserved electrostatic interactions between the BCoil of the BCoil-DDxF motif and the DxYI motif. A conserved arginine (R) in the BCoil and a conserved aspartic acid (D) in the DxYI motif are key residues mediating this interaction (Figure 1A, Figure 2A, 2B). In accordance with their predicted interaction, these residues show a strong evolutionary coupling (Supplementary Figure 3). Furthermore, the predicted interaction of BCoil-DDxF and DxYI is supported by a recent cryo-EM structure of human condensin II with fragments of M18BP1.^47^ This structure, although it does not include DxYI itself, places the residues immediately preceding this motif in line with our predicted interaction location. Together, these observations point to a conserved synergistic role for the BCoil-DDxF and DxYI motifs in regulating condensin II activation. Finally, we calculated for each residue of Knl2 the fraction of predicted models in which it has an interaction with CAPG2, and projected the ‘conserved interaction score’ onto the representative predicted structure of Pacific oyster Knl2-CAPG2. This showed that the elements facilitating the Knl2-CAPG2 interaction across species are exclusively defined by the SANT, BCoil-DDxF and DxYI motifs, with no conserved contact sites via the SANTA domain or the Ck and DYYFSD motifs (Figure 2C).

**Figure 2:**
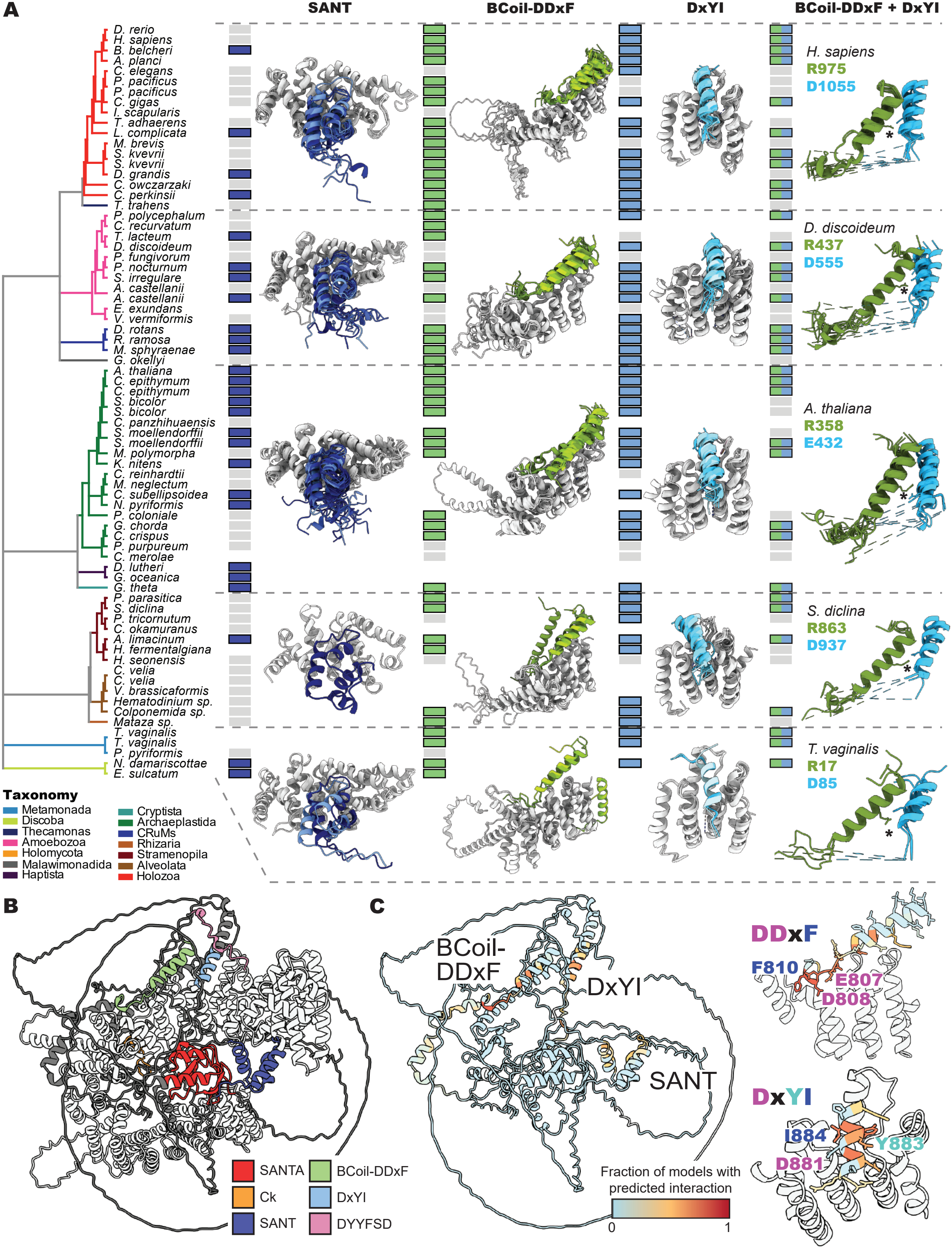
AlphaFold3 structures of Knl2-CAPG2 reveal binding properties of Knl2 C-terminal features. **A)** Phylogenetic tree of species for which AlphaFold3 Knl2-CAPG2 co-folds were generated and analysed. Branch colors correspond to species taxonomy as specified by in-figure legend. Rectangles indicate presences and absences of features from Knl2, where gray squares indicate conserved features which are not predicted to have a high-confidence interaction with CAPG2, and colored rectangles indicate that a high-confidence interaction is predicted for this feature in this species. The depicted structures are superposition alignments of all interacting features in each clade as indicated. Knl2 features are colored according to their general color assignment. The gray structures are superpositions of predicted Knl2-interacting surfaces from the respective CAPG2 orthologs. The rightmost column shows high-confidence interactions between the BCoil-DDxF (green) and DxYI (blue) motifs, where major interacting side-chains of residues in representative species are additionally shown (indicated with ‘*’ and described in in-figure text). **B)** AlphaFold3 structure prediction of Pacific oyster (Crassostrea gigas) Knl2 (dark gray) and CAPG2 (light gray). Conserved features in Knl2 are colored following in-figure legend. **C)** AlphaFold3 structure prediction of C. gigas Knl2 co-folded with CAPG2 (not shown) as in B. Residues on Knl2 are colored based on the fraction of models with a predicted interaction of homologous residues with CAPG2 across our complete set of predicted structures following in-figure legend. Right shows zoom-ins of the BCoil-DDxF and DxYI motifs with the per-residue fraction of models across species with a predicted interaction to CAPG2, with the corresponding interaction interface of CAPG2 shown in light gray. Residues are colored in accordance with the standard protein alphabet scheme by MEME-suite in the text labels on the zoom-ins.^107^

We next set out to test the contribution of each conserved Knl2 C-terminal feature to condensin II activation. For this, we quantified condensin II levels on mitotic chromosomes in M18BP1-depleted HeLa cells conditionally expressing M18BP1 mutants with deletions of one of the conserved features (Supplementary Figure 4). Based on our observations from the predicted co-folds, we split up the DDxF motif into the core DDxF motif, which corresponds with the previously reported region of M18BP1 that interacts with NCAPG2 (cDDxF),^46^ and the BCoil, which we hypothesise binds the DxYI motif (Figure 2A). Condensin II quantifications showed that while the SANT domain was dispensable for condensin II activation, each of the conserved motifs were essential, including DYYFSD despite the lack of predicted interaction to NCAPG2 (Figure 2, Figure 3B-C). None of the mutants affected the levels of CENP-A at centromeres (Figure 3 D-E).

**Figure 3:**
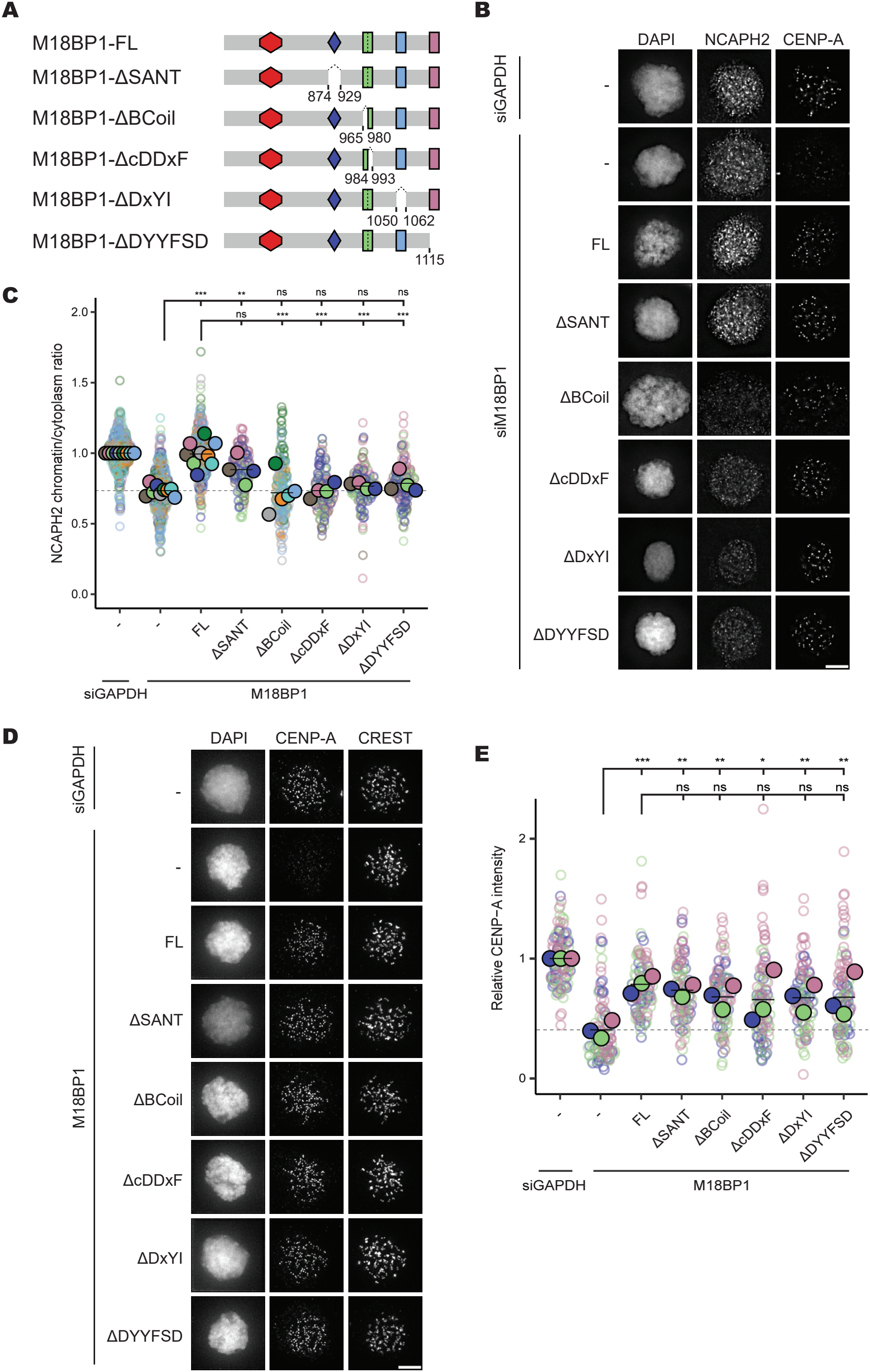
The conserved Knl2 C-terminal motifs are essential for condensin II activity. **A)** Schematic overview of M18BP1 deletion mutants. **B)** Representative images of nocodazole-treated HeLa cells treated with siRNA to GAPDH or M18BP1 and with (FL/ΔSANT/ΔBCoil/ΔcDDxF/ΔDxYI/ΔDYYFSD) or without (-) induced expression of M18BP1 mutants. Cells were stained with DAPI, NCAPH2 and CENP-A. Images shown represent single z-slices. Scale bar: 5 μm. **C)** Sina plot showing quantifications of the experiments described in B. Each small dot indicates a single cell, large dots represent means of replicates. Statistical significance was determined by Dunnett’s test on the per-replicate means. P-values: ns, non-significant; *, p<0.05; **, p<0.01; ***, p<0.001. **D)** Representative images of nocodazole-treated HeLa cells treated with siRNA to GAPDH or M18BP1 and with (FL/ΔSANT/ΔBCoil/ΔcDDxF/ΔDxYI/ΔDYYFSD) or without (-) induced expression of M18BP1 mutants. Cells were stained with DAPI, CENP-A and CREST. Images shown represent maximum intensity projections. Scale bar: 5 μm. **E)** Sina plot showing quantifications of the experiments described in D. Each small dot indicates a single cell, large dots represent means of replicates. Statistical significance was determined by Dunnett’s test on the per-replicate means. P-values: ns, non-significant; *, p<0.05; **, p<0.01; ***, p<0.001.

### Knl2 diversified as two co-evolving modules during eukaryotic evolution

The features of Knl2 important for MIS18 complex assembly, Knl2 localisation to centromeres and CENPA loading co-occur in the N-terminal regions of Knl2 orthologs, whereas Knl2 features essential for the activation of condensin II co-occur in the C-terminal region (Figure 3). In addition, the coherent organisation of the functional features in the protein coincides with co-evolution patterns: the N-terminal features more closely co-evolved with MIS18 and CENPA (Figure 1C), and with each other (Figure 4A), whereas the C-terminal features more closely co-evolved with the condensin II complex (Figure 1C), and with each other (Figure 4A). Together, these patterns suggest that the Knl2 N- and C-terminal regions may be functionally independent. Furthermore, this distinct pattern of co-evolution between the Knl2 N- and C-terminal regions is not due to phylogenetic biases, as we found multiple distinct lineages of eukaryotes in which the N-terminal features, but not C-terminal features, are conserved, and vice versa (Figure 1B, Figure 4B). For example, fungal Knl2 orthologs only encode the N-terminal SANTA domain and the Ck motif (Figure 1B, Figure 4B), and this loss of Knl2 C-terminal features coincides with the loss of condensin II. Such co-loss of Knl2 C-terminal features and condensin II is found in a multitude of divergent eukaryotic lineages (Supplementary figure 1, Figure 1C). Conversely, Knl2 C-terminal features are often conserved in orthologs lacking the Knl2 N-terminal features, such as in the eukaryotic supergroups CRuMs, SAR and amoebozoa. Furthermore, we found several independently evolved cases where the conserved features of Knl2 are distributed into two different genes. This fate independently evolved, once in rhodophyta, four times in amoebozoa and at least twice in chloroplastida (Figure 4B, Supplementary Figure 5). Thus, Knl2 N-terminal features (SANTA, Ck & AT-hook) and Knl2 C-terminal features (SANT, DDxF, DxYI & DYYFSD) display strikingly disconnected patterns of conservation across species, supporting the notion that these are functionally separable in evolution.

**Figure 4:**
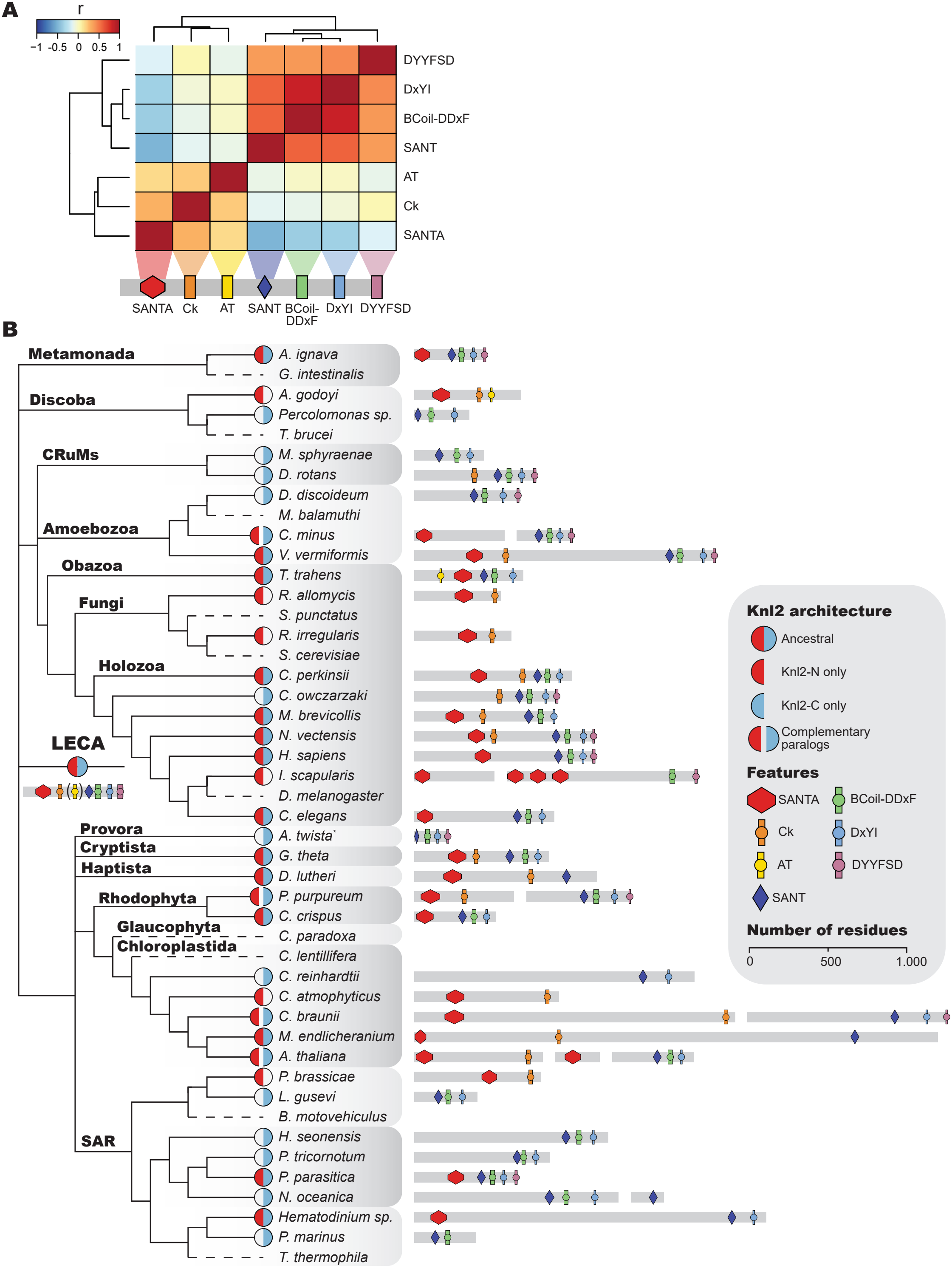
Knl2 diversified as two co-evolving modules during eukaryotic evolution. **A)** Heatmap showing Pearson’s correlation coefficients (r) for phylogenetic profiles of features across Knl2 orthologs. Dendrograms were clustered on Euclidean distances. **B)** Knl2 architectures in a representative set of eukaryotic species. Major fates of Knl2 evolution are plotted at leaf tips. *The A. twista Knl2 ortholog is likely a fragment of an ortholog. However, no other sampled provora transcriptome contained a more complete Knl2 ortholog and the A. twista ortholog is therefore shown to maintain provora representation.

Based on our phylogenetic analysis of features in Knl2 orthologs, we identified four major outcomes of Knl2 conservation: 1) the ancestral architecture, defined by retention of (nearly) all conserved features in a single gene, 2) Knl2-N only, defined by the loss of the C-module, 3) Knl2-C only, defined by the loss of the N-module, and 4) ‘Complementary paralogs’: broad retention of conserved features but distributed over two or more genes, i.e. Knl2-N and Knl2-C are both present, but are encoded on different loci. We found these four outcomes in all major lineages of eukaryotes, showing that deviations from the ancestral state have recurrently evolved in evolutionarily distant lineages (Figure 1B, Figure 4B). Taken together, the dynamic evolution of Knl2 across eukaryotes follows a bimodular mode corresponding to the N-terminal (Knl2-N) and C-terminal (Knl2-C) halves of the ancestral protein.

### The Knl2-N and Knl2-C modules are functionally separable in human cells

We next explored whether the N- and C-terminal regions of Knl2 are functionally separable along these co-evolutionary modules. We tested this in human cells, which naturally express both modules in a single gene. To this end, we expressed the human equivalents of the Knl2 modules in M18BP1-depleted HeLa cells (Supplementary Figure 4). In accordance with previous work,^55^ cells expressing the N-terminal part of M18BP1, encompassing amino acids 1-874 and including the SANTA domain, had centromeric CENP-A levels comparable to those expressing full-length M18BP1 (Figure 5B-C). However, the N-terminal module did not restore condensin II activity, as measured by NCAPH2 enrichment on chromatin (Figure 5D-E). Conversely, M18BP1-depleted cells expressing the C-terminal part of M18BP1, encompassing amino acids 849-1132 and including the SANT domain and the three conserved motifs, had strongly diminished centromeric CENP-A levels, similar to those of M18BP1-depleted cells (Figure 5B-C). Yet, the condensin II levels were fully rescued in these cells to comparable levels of full-length M18BP1 (Figure 5D-E). Thus, the N-terminal module was sufficient for CENP-A loading but dispensable for condensin II activation, while the C-terminal showed an opposite functionality. The co-evolving modules of M18BP1 are therefore functionally separable and complementary in shaping mitotic chromatin architecture in human cells.

**Figure 5:**
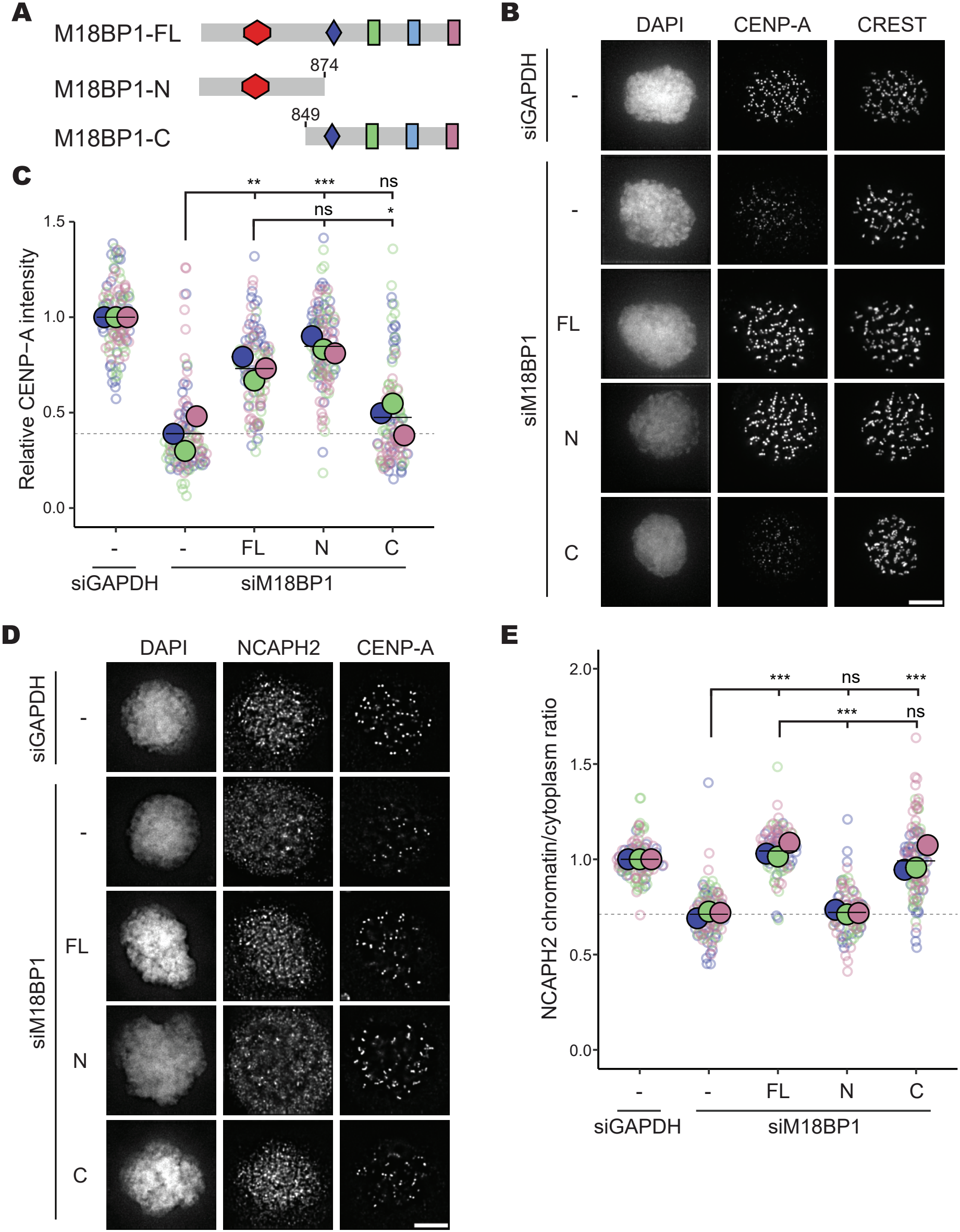
The Knl2-N and Knl2-C modules are functionally separable in human cells. **A)** Schematic overview of M18BP1 constructs. **B)** Representative images of nocodazole-treated HeLa cells treated with siRNA to GAPDH or M18BP1 and with (FL/N/C) or without (-) induced expression of M18BP1 mutants. Cells were stained with DAPI, CENP-A and CREST. Images shown represent maximum intensity projections. Scale bar: 5 μm. **C)** Sina plot showing quantifications of the experiments described in B. Each small dot indicates a single cell, large dots represent means of replicates. Statistical significance was determined by Dunnett’s test on the per-replicate means. P-values: ns, non-significant; *, p<0.05; **, p<0.01; ***, p<0.001. **D)** Representative images of nocodazole-treated HeLa cells treated with siRNA to GAPDH or M18BP1 and with (FL/N/C) or without (-) induced expression of M18BP1 mutants. Cells were stained with DAPI, NCAPH2 and CENP-A. Images shown represent single z-slices. Scale bar: 5 μm. **E)** Sina plot showing quantifications of the experiments described in D. Each small dot indicates a single cell, large dots represent means of replicates. Statistical significance was determined by Dunnett’s test on the per-replicate means. P-values: ns, non-significant; *, p<0.05; **, p<0.01; ***, p<0.001.

### Knl2 paralogs in *Arabidopsis thaliana* are compositionally and functionally complementary for centromere inheritance and condensin II activation

Previous studies have reported on the evolution and function of Knl2 in land plants.^52,56–62^ The loss of the Knl2 C-terminal part, including the SANT domain, was noted as a key evolutionary event.^52,56,58,62^ Contrasting these reports, we found that the Knl2-C module is highly conserved across land plants, but that it is encoded on a separate gene from the well-characterized gene encoding the N-terminal module (Figure 6A). This fate has recurrently evolved across eukaryotes (Figure 4), and we identified at least one independent instance of complementary paralogs arising in rhodophyta and twice in chloroplastida (Figure 6A). We infer that the complementary paralogs are the result of duplications which independently occurred in the rhodophyte *Porphyridium purpureum*, the charophyte *Chara braunii*, and in the ancestor of all land plants (Figure 6A). In support of this notion, we find an apparent pseudo-SANTA domain in the N-terminal region of the gene corresponding to the C-module in *P. purpureum* (Supplementary Figure 6).

**Figure 6:**
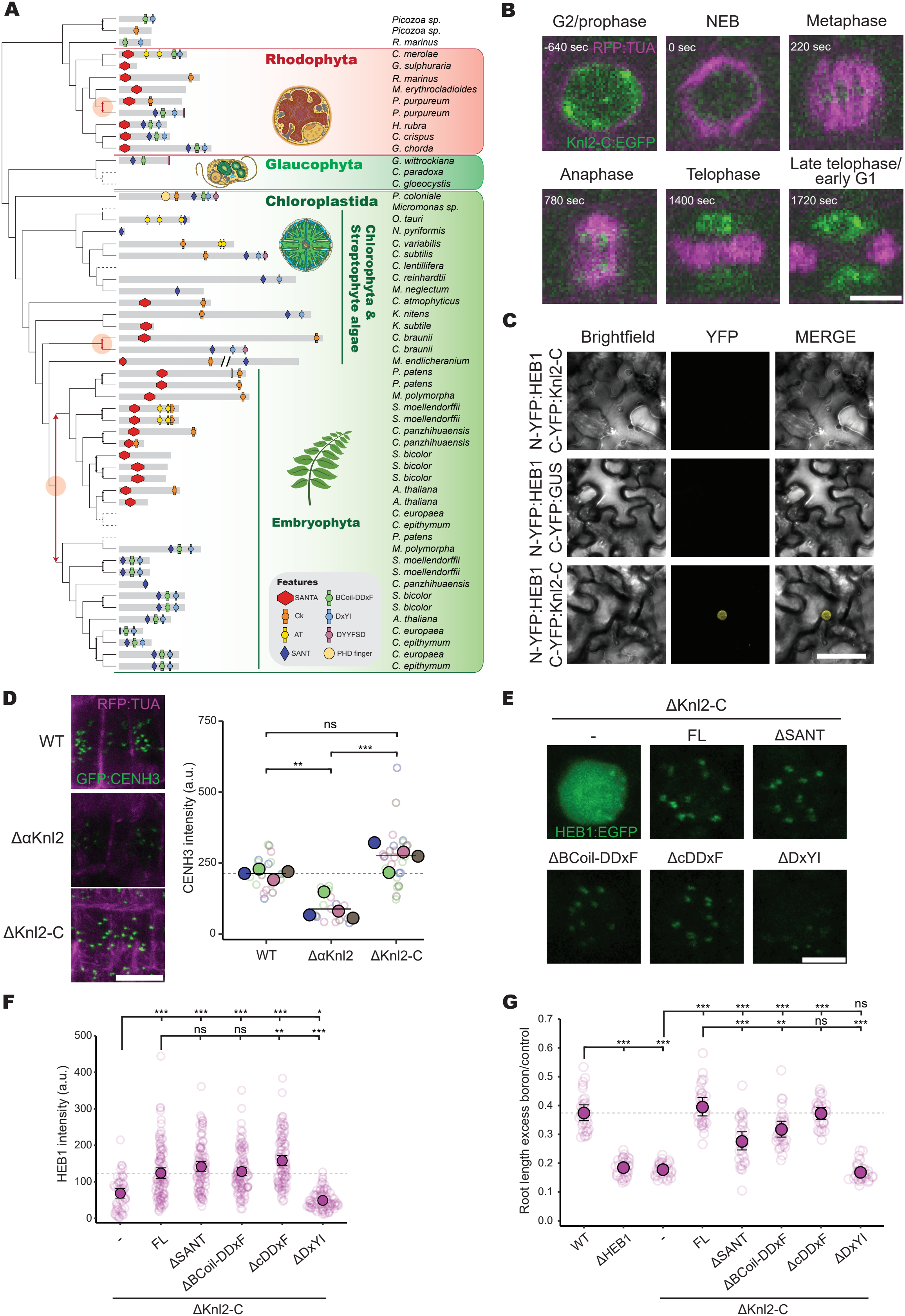
Knl2 paralogs in Arabidopsis thaliana are compositionally and functionally complementary for centromere inheritance and condensin II activation. **A)** Knl2 orthologs projected on Archaeplastida phylogeny, revealing recurrent evolution of complementary paralogs fate (highlighted by red shade around the node). Illustrations of representative species are from Keeling & Eglit.^118^ **B)** Stills of timelapse showing Knl2-C:mEGFP (green) localisation across M-phase progression in root tips of 5-day-old A. thaliana seedling cells, related to video 1. α-Tubulin (TUA) is shown in magenta. Timings shown above are relative to nuclear envelope breakdown (NEB). Scale bar: 5 μm. **C)** Biomolecular fluorescence complementation assay showing fluorescence complementation of N-YFP:HEB1 and C-YFP:Knl2 in Nicotiana benthamiana leaf epidermal cells. Complementary YFP fragments fused to GUS were used as negative control. Scale bar: 50 μm. **D)** Left shows representative images of GFP:CENH3 (green) foci and RFP:TUA (magenta) root meristem cells in Knl2-WT, and upon αKnl2 and Knl2-C knockouts. Scale bar: 10 μm. Right shows sina plot of quantification of CENH3 foci intensities. Small dots represent averages per cell, large filled-out dots averages per root. Statistical significance was determined by ANOVA followed by Tukey HSD for all pairwise comparisons on the averages per-mean replicates. P-values: ns, non-significant; *, p<0.05; **, p<0.01; ***, p<0.001. **E)** Representative images of G2 root meristem cells expressing HEB1:GFP (green) and a knockout of Knl2-C, with either no expression (-) or with expression of Knl2-C mutants. Scale bar: 5 μm. **F)** Quantification of HEB1:GFP levels at centromeres of G2 root meristem cells with a knockout of Knl2-C, and either no expression (-) or with expression of Knl2-C mutants. Statistical significance was determined by Dunnett’s test. P-values: ns, non-significant; *, p<0.05; **, p<0.01; ***, p<0.001. **G)** Sina plot showing root length of 10-day-old A. thaliana seedlings upon excess boron exposure relative to growth under normal boron levels. Statistical significance was determined by Dunnett’s test. P-values: ns, non-significant; *, p<0.05; **, p<0.01; ***, p<0.001.

Our model of Knl2 function and evolution suggests that the complementary paralogs found in land plants independently regulate their respective functions, where Knl2-N, but not Knl2-C, is essential for the deposition of CENH3 (the *A. thaliana* CENPA ortholog) and Knl2-C is essential for condensin II activation. To test this, we analysed functions of αKnl2 (corresponding to Knl2-N; At5g02520) and Knl2-C (At3g53440) paralogs in *A. thaliana*. We found that Knl2-C localised to nuclear foci, consistent with a centromeric localisation, in interphase until nuclear envelope breakdown and reemerged in late-anaphase (Video 1, Figure 6B), similar to the localisation of αKnl2 and Knl2 in chicken cells.^56,63^ Thus, Knl2-C is indeed a chromatin-bound protein with cell cycle dynamics similar to αKnl2.

AlphaFold3 predicted *A. thaliana* Knl2-C to interact with HEB1 (the *A. thaliana* CAPG2 ortholog) via its conserved features (Supplementary Figure 2; Figure 2). We verified this interaction by bimolecular fluorescence complementation (BiFC) (Figure 6C). Importantly, while knockout of Knl2-N strongly reduced CENH3 levels, knockout of *A. thaliana* Knl2-C did not (Figure 6D). Instead Knl2-C knockout disrupted HEB1 loading onto centromeres in G2 (Figure 6E-F). Rescue experiments with Knl2-C constructs that lack a conserved feature revealed that only the DxYI motif was essential for HEB1 localisation at centromeres (Figure 6E-F).

To examine condensin II function in Knl2-C mutants, we next assessed tolerance of *A. thaliana* plants to boron. Such tolerance relies on condensin II activity, as plants with knockouts of condensin II subunits show severe root growth defects upon excess boron exposure.^64^ In line with our findings that knockout of Knl2-C causes HEB1 mislocalization, knockout of Knl2-C leads to a severely truncated root growth upon boron exposure (Figure 6G). This was rescued by expression of a Knl2-C mutant lacking the cDDxF motif, and rescued to a slightly lesser degree by mutants lacking either the SANT domain or the BCoil-DDxF (Figure 6G). This suggests a subtle effect of the SANT domain and BCoil-DDxF motif on condensin II functionality in *A. thaliana*. In line with the highly reduced levels of HEB1 localisation on G2 centromeres, a deletion of the DxYI motif led to severely reduced root growth upon excess boron exposure (Figure 6G). The DxYI motif is thus essential for condensin II functionality in plant cells.

## DISCUSSION

We have shown that the Knl2 orthologous group is defined by two modules which distinctly co-evolve with functional interactors and independently regulate separate functions, making Knl2 architecture predictive of its functionality across eukaryotes. Our co-evolutionary analyses point towards this strong predictive power of Knl2 composition for its function, and our experimental analysis in both human and plant cells indeed confirms the functional separability of Knl2-N and Knl2-C as ancestral and conserved across eukaryotic diversity. Combined, our findings provide a remarkable case of a single protein that both from an evolutionary as well as a functional perspective operates as two independent modules.

Our work highlights the potential of eukaryote-wide evolutionary analyses for discovery of conserved mechanistic insights. Beyond uncovering the bimodular nature of Knl2 architecture, we have identified several highly conserved motifs which are all essential for condensin II activation in human cells. One of these, the DxYI motif, is also essential for condensin II activation in *A. thaliana,* showing its ancestral relevance for chromosome condensation. While not essential in *A. thaliana*, we infer the other motifs, especially BCoil-DDxF, to be widely relevant for chromosome condensation in other lineages, based on our predictions of strong structural conservation of interactions with CAPG2 orthologs. Our findings reveal a complex interplay of these motifs for condensin II activation. The DYYFSD motif is sparsely conserved in different lineages (Supplementary Figure 1), and it is not predicted to interact with CAPG2, yet in human cells it is required for condensin II loading on mitotic chromosomes (Figure 3B-C). We note that the DYYFSD sequence shows similarities to the cDDxF and DxYI motifs, suggesting that DYYFSD may compete for binding to a shared pocket on CAPG2. Furthermore, the cDDxF motif is essential for condensin II activity in human cells (Figure 3B-C),^46^ and our AlphaFold analysis placed the *A. thaliana* BCoil-DDxF motif on CAPG2. However, it was not essential for condensin II activity in *A. thaliana* in our assays (Figure 6G). In human, the cDDxF motif outcompetes the condensin II antagonist MCPH1 to effectuate condensin II activation.^46^ We were unable to identify a MCPH1 ortholog in *A. thaliana*, which might explain why the cDDxF motif in this species is not as important for condensin II activation. Together, our data point to the DxYI motif as the ancestral driver of Knl2-mediated regulation of condensin II functionality, with other motifs playing accessory roles which may be co-opted for additional regulatory layers, as is the case in the human MCPH1-mediated regulation of condensin II.

Multiple lineages of eukaryotes split Knl2-N and Knl2-C in complementary paralogs, which we attribute to recurrent duplication-degeneration-complementation (DDC) dynamics shaping Knl2 paralog evolution and subfunctionalisation.^65,66^ Indeed, the presence of what appears to be a pseudo-SANTA domain in the Knl2-C paralog of the red alga *P. purpureum* points at a recent duplication of which the Knl2-C paralog is still in the process of losing its SANTA domain (Supplementary Figure 6). Yet, most lineages maintain Knl2 in a single protein. Considering the separability of Knl2 modules in human cells, it raises the question why these lineages did not evolve the complementary paralog fate. One possibility as to why these species never evolved the ‘complementary paralogs’ fate, is that it requires an initial duplication of Knl2, which may be poorly tolerated due to dosage sensitivity, and so these lineages are entrenched in their current configuration.

The dynamic evolution of the Knl2-N and Knl2-C modules underscores the plasticity of the cellular machinery involved in chromosome segregation during eukaryotic cell division, which is exemplified by the rapid evolution of CENPA loading machinery as well as centromeres themselves.^21,22,27,30^ Knl2-N is absent from numerous lineages, despite the fact that CENPA is strongly conserved (Supplementary Figure 1),^26^ implying widespread evolution of lineage-specific mechanisms of CENPA loading. Indeed, the fission yeast *Schizosaccharomyces pombe* lacks a Knl2 ortholog and instead, *S. pombe* expresses a protein dubbed Eic1, which performs an analogous function to facilitate CENPA incorporation into centromeres.^67^ We currently lack mechanistic knowledge of CENPA loading across the majority of eukaryotic diversity, but it seems likely that more such cases exist in species lacking the Knl2-N module. Losses of the Knl2-C module closely align with losses of condensin II, which are notably common across eukaryotic diversity.^32^ Such losses of the condensin II complex are associated with fundamental changes in interphase chromosome organisation.^32,68–70^ The loss of Knl2-C is therefore likely accompanied by far-reaching changes in chromatin organisation.

The surprising uncoupling between Knl2-N and Knl2-C combined with high rates of sequence divergence across eukaryotes makes it non-trivial to elucidate the evolutionary history of Knl2, and to accurately infer the presences and absences of orthologs. Previous works on the evolution of Knl2 in plants noted the absence of the SANT domain as a major evolutionary event,^56,58^ and searches based exclusively on Knl2-N have led to inferences of complete Knl2 loss.^58,62^ However, we here report that the SANT domain together with other C-terminal features are present in plants, but that these are encoded on a separate gene (Figure 6A). Ali *et al.* recently experimentally characterised the *A. thaliana* Knl2-C ortholog At3g53440 which they named HDL, and their phylogenetic analysis did not resolve its membership of the Knl2 orthogroup^71^. These observations underscore the importance of iterative domain-specific homology search approaches coupled to phylogenetic reconstruction for such analyses, particularly for fast-evolving proteins like those associated with SMC complexes and centromeres.^26,29,32,34,35^

A key question that arises from our observations is: why are Knl2-N and Knl2-C together in a single gene? Phylogenetic analysis of the SANTA and SANT domains revealed that they have distinct evolutionary origins, showing that the ancestral architecture of Knl2 was the result of a gene fusion during eukaryogenesis (Supplementary Text 1). This fusion is unlikely to be a ‘frozen accident’, as both modules are key orchestrators of mitotic and meiotic chromosome organisation. The work on Knl2-C in plants is informative here. Consistent with our findings, *Ali et al.* show At3g53440 (Knl2-C, but HDL in Ali *et al.*) to be a centromeric protein in *A. thaliana*,^71^ and its depletion led to a reduced number of chromocenters, which we interpret as the clustering of centromeres observed in species lacking condensin II. Interestingly, they report Knl2-C to interact with a number of histone modifiers, including H3K9 methyltransferases and the histone deacetylase HDA6, pointing to a role for Knl2-C in the regulation of heterochromatin.^71^ H3K9 methylation forms an important factor in establishing the pericentromere-centromere boundary in both human and plants,^72–74^ implying that this interaction between Knl2-C and H3K9 methyltransferases may be important to maintain centromere boundaries in plant cells. The C-terminal region of human M18BP1 was previously identified as a centromeric interaction platform for the histone acetyltransferase KAT7.^75^ In turn, the activity of KAT7 prevents the spread of H3K9-methylated heterochromatin into the active centromere through its histone acetyltransferase activity.^75^ Thus, in both human and *Arabidopsis*, Knl2-C interacts with histone modifiers, which differ in their downstream effect on chromatin state, but are in both cases linked to the maintenance of centromere boundaries. Perhaps this is an ancestral function of Knl2. Moreover, we identified a chromo domain in Knl2 orthologs in species of the amoebozoan class Variosea (Supplementary Figure 5). The chromo domain is primarily known to bind methylated lysines in the H3 tail,^76^ including at pericentromeres,^77^ suggesting Knl2 orthologs could directly bind to pericentromeres in these species. Taken together, the combination of the CENPA loading capacities of Knl2-N to the boundary-maintaining and condensin II-activating properties of Knl2-C may have ensured the stability of proto-eukaryotic centromeres, suggesting an adaptive benefit of combining Knl2-N and Knl2-C into a single gene.

The fusion that united the Knl2 modules may have had implications for the emergence of modern centromeres. Knl2-C is responsible for condensin II activation, but it is also involved with demarcating the heterochromatin boundaries of the centromere through interactions with chromatin modifiers. The histone modifiers that Knl2-C interacts with in *Arabidopsis* are not only involved in centromere boundary formation, as H3K9 methylation is also an important mechanism for transposable element (TE) silencing across eukaryotes,^78–80^ and HDA6 is also a known TE silencing factor in plants.^81^ Furthermore, it has been shown that condensins, and particularly condensin II, are also involved in TE silencing, including at plant pericentromeres.^82–84^ Together, these interactions of Knl2-C suggests that it could have ancestrally had a role related to TE silencing via both condensin II activation and through interactions with histone modifiers. Numerous eukaryotic lineages employ domesticated TEs to form centromeres, suggesting that this may have been the ancestral centromere architecture.^18,22,85–88^ The eventual coupling of Knl2-N to a TE-silencing Knl2-C would have introduced a CENPA loading factor to TEs, which may have led to the co-option of TEs into CENPA marked centromeres. From this hypothesis, it follows that ancestral centromeres were TE-based and satellite-based centromeres evolved from these via the establishment of higher-order repeats from the original TEs, which is indeed reported to occur in eukaryotic evolution.^22^ While speculative, this model suggests that the fusion of Knl2-N and Knl2-C played a central role in the origin of the modern eukaryotic centromere, in which Knl2 is responsible for CENPA loading, condensin II activation both at the centromere but also genome-wide, and the maintenance of centromere boundaries.

Our model of Knl2 bimodularity predicts that its two functions were spatiotemporally coupled in ancestral eukaryotes, i.e. that CENPA loading and condensin II activation occurred at the same moment in the cell cycle, likely shortly before, or at the time of mitotic onset where condensin II activation is required. This is supported by the observation that diverse eukaryotic species load CENPA during late G2/mitotic onset.^89–91^ In human cells, however, CENPA loading and condensin II activation are temporally separated, occurring at early G1 and late G2 respectively.^46,49–51^ This temporal disconnection may therefore be a derived feature. As a consequence, human cells require a strong regulation of the Knl2 condensin II activation functionality to prevent premature activation already during telophase/early G1.^46–48^ The fusion of Knl2-N and Knl2-C during eukaryogenesis may thus have benefited the co-regulation of these processes in ancestral eukaryotes, and that remains so in extant species that retained CENPA loading at late G2/early M-phase.

## METHODS

### Eukaryotic dataset assembly

A dataset of species representing the major lineages of eukaryotic diversity was adapted from Potter *et al.* and Van Hooff *et al*.^32,92^ Proteomes were selected on completeness as assessed by BUSCO score using the eukaryota_odb10 dataset.^93^ Several additional species were included in the present study, including from the EukProt set,^94^ a complete overview of all included species is available in Supplementary Table 1.

### Ortholog detection

Detection of orthologs was performed following methods described before.^26,29,32^ In brief, iterative and manually curated sequence homology searches were performed using the HMMER 3.1b2 package methods hmmsearch and jackhmmer.^95^ For the detection of Knl2 orthologs, initial searches were based on iterative hmmsearch-based searches on the SANTA and SANT domains. After initial discovery of conserved motifs in Knl2 orthologs, these were in addition used as query profiles for comprehensive ortholog detection. For putative orthologs with folded domains (SANTA and SANT), phylogenetic trees were inferred using IQ-TREE v3.0.1,^96^ allowing for the determination of *bona fide* orthologous relations. Putative orthologs were scrutinised on a per-case basis. This included I) protein structure prediction using AlphaFold2,^97^ AlphaFold3,^98^ and ESMFold,^99^ followed by structure-based homology searches using the FoldSeek webserver (last accessed 15-10-2026),^100^ and II) sequence-based searches using the eggNOG v5 webserver,^101^ the HHpred webserver,^102^ and the online HMMER webserver.^103,104^ Protein structures were predicted using a local installment of AlphaFold3,^98^ via the ColabFold implementation of AlphaFold2,^97,105^ or the ESMFold webserver.^99^. For the homology searches presented in Supplementary Figure 6A, the online HHpred tool was used with the “align two sequences” option, with the MSA generation iterations set to 0.

### Protein structure analysis

AlphaFold3 co-fold structures were analysed using AlphaBridge.^54^ For the analysis in Figure 2, AlphaFold3 output was parsed using in-house scripts. High-confidence interactions were determined as occurring in at least 3 out of 5 predicted models, a contact probability of ≥ 0.5, a predicted alignment error (PAE) ≤ 10 Å and an interaction interface that spans ≥ 25% of the feature length. For the analysis shown in Supplementary Figure 3, EVcouplings was run on the C-terminal region of human M18BP1 (780-1132) through the EVcouplings webserver (used on 3-11-2026) with bitscore cutoff 0.1, and the results were visualised using EVzoom (evzoom.org).^106^

### Motif discovery

Protein motif discovery and profiling was initially performed using the MEME-suite v5.5.3 package,^107^ and later refined using the ConFeaX approach as described by Tromer *et al.*^108^ For the ConFeaX method, MAFFT v7.525 and the HMMER 3.1b2 package were used.^95,109^ All motif calls were manually curated and verified.

### Visualisation

Phylogenetic trees obtained from the analyses were visualised and annotated using iTOL v6.^110^ Protein structures were visualised and annotated using ChimeraX.^111^ Images were visualised using Fiji (https://fiji.sc). All final figures were prepared using Adobe Illustrator.

### HeLa FlpIn T-REx Cell culture

HeLa FlpIn T-REx cells were cultured in Dulbecco’s Modified Eagle Medium (DMEM; Gibco) supplemented with 9% tetracycline-free fetal bovine serum and 100 μg/ml penicillin-streptomycin (P0781; Sigma-Aldrich).

### Plasmids and cloning

LAP-M18BP1 full length and mutants were cloned into a pCDNA5 vector using a PCR-based strategy as before.^112^ The M18BP1 insert was isolated from Addgene plasmid #134179.^113^ All constructs are resistant to the siRNA used in the present study through synonymous mutations. The M18BP1 constructs equate to the following coordinates of the full length protein; M18BP1-N: 1-874, M18BP1-C: 849-1132, M18BP1-ΔSANT: 1-874 fused to 929-1132, M18BP1-ΔBCoil: 1-965 fused to 980-1132, M18BP1-ΔcDDxF: 1-984 fused to 993-1132, M18BP1-ΔDxYI: 1-1050 fused to 1062-1132 and M18BP1-ΔDYYFSD: 1-1115. All primers are listed in Supplementary Table 2. HeLa FlpIn T-REx cell line generation HeLa FlpIn T-REx cells were cotransfected with pCDNA5 constructs with the gene of interest and construct of pOG44 recombinase Flp-Recombinase Expression Vector (Invitrogen, Cat# V600520) in a 1:9 ratio with Fugene HD (E2311; Promega) as per the manufacturer’s instructions. Transfected cells were selected after 24 hours with 200 μM hygromycin B (10843555001; Roche) for minimally ∼3 weeks, and were kept on 200 μM hygromycin B for subsequent culturing. Nontransfected HeLa FlpIn T-REx cells were used as control for selection efficiency in the initial ∼3 weeks of selection.

### siRNA and transfection

The siRNAs targeting GAPDH (D-001830-01-50; Dharmacon) and M18BP1 (5’-GAAGUCUGGUGUUAGGAAAUU-3’)^45^ were purchased from Dharmacon. HeLa FlpIn T-REx cells were transfected with siRNAs at 100 nM using the HiPerFect (Qiagen) transfection reagent according to the manufacturer’s instructions. After 24h, the RNAi medium was replaced. For the experiments in Figure 3D-E and Figure 5B-C, cells were fixed after 72 hours following siRNA transfection. For the experiments shown in Figure 3B-C and Figure 5D-E, cells were fixed after 48 hours following siRNA transfection.

### Immunofluorescence staining in HeLa cells

HeLa FlpIn T-REx cells were grown on 12-mm coverslips. For the experiments in Figure 3E-F and Figure 5 B-C, cells were pre-extracted for 1 min with 0.1 M PHEM buffer (60 mM PIPES, 25 mM HEPES, 2 mM MgCl_2_, 10 mM EGTA, pH 6.9) with 0.5% Triton-X-100, followed by fixation for 10 min with 4% PFA (Electron microscopy sciences, Cat# 15710) in PBS. The cells were then washed 3x with PBS followed by permeabilization with 0.1% triton X-100 in PBS for 2 min. For the experiments shown in Figure 3 B-D and Figure 5D-E, cells were put on ice for 5 minutes prior to fixation to induce cold shock, followed by fixation for 10 min with 4% PFA (Electron microscopy sciences, Cat# 15710) in cooled PBS. The cells were then washed 3x with cooled PBS. For the experiment shown in Supplementary Figure 4, cells were fixed for 10 min with 4% PFA (Electron microscopy sciences, Cat# 15710). The cells were then washed 3x with PBS followed by permeabilization with 0.1% triton X-100 in PBS for 2 min. Following fixation, samples were blocked with 2% BSA diluted in PBST for 20 min. After blocking, cells were incubated with primary antibodies diluted 1:1000 in PBST containing 2% BSA for 1 h at room temperature in humid conditions. Subsequently, cells were washed three times with PBS and incubated with secondary antibodies and DAPI diluted 1:1000 in PBST containing 2% BSA for 1 h at room temperature. Then, cells were washed three times with PBS. Finally, coverslips were sequentially rinsed in 70% and 100% ethanol, air-dried, and mounted on glass slides with Prolong Gold antifade. The antibodies and dyes used for stainings in Figure 3, Figure 5 and Supplementary Figure 4 were DAPI (Sigma-Aldrich, D9542-1MG, 1 µg/mL) mouse anti-CENP-A (Enzo, ADI-KAM-CC006-E, 1:1,000), human anti-CREST (Antibodies Inc., #15-234, 1:1,000), rabbit anti-NCAPH2 (Abcam, ab221722, 1:1,000), GFP-Booster VHH Nanobody fused to Atto-488 (Chromotek, gba-488-100, 1:1,000), goat anti-rabbit fused to Alexa 568 (Invitrogen (Mol. Probes), A11036, 1:1,000), goat anti-mouse fused to Alexa 568 (Invitrogen (Mol. Probes), A11031, 1:1,000), and goat anti-human fused to Alexa 647 (Invitrogen (Mol. Probes), A21445, 1:1,000).

### Plant materials and growth conditions

*Arabidopsis thaliana* Columbia-0 (Col-0) was used as the wild type. Plants were grown on half-strength Murashige and Skoog (MS) medium supplemented with 1% (w/v) sucrose and 1.5% (w/v) agar at 22°C under long-day conditions (16h light/8h dark). The transfer DNA insertion lines SALK_052138 (ΔKnl2-C) and SALK_039432 (ΔαKnl2) were obtained from the *Arabidopsis* Biological Resource Center. Reporter lines for CENH3 and α-Tubulin were as previously used.^114^

### Image acquisition and quantification

All images were acquired on a brightfield deconvolution system (DeltaVision Elite Applied Precision/GE Healthcare) with a 100×/1.40 NA UPlanSApo objective (Olympus) and imaging medium with *n* = 1.5160 (20130/20127-RCF; Cargille Laser Liquid) using SoftWorx 6.0 software (Applied Precision/GE Healthcare). Images were acquired as z-stacks at 0.2-μm intervals for 50 stacks using Photometrics Coolsnap HQ^2^ camera (Roper Scientific) and deconvolved using SoftWoRx. For the experiments in Figure 3E-F and Figure 5B-C, images were quantified using ZEISS Arivis Vision4D Pro v4.1 software. First, the Blob Finder tool was used to detect spuriously large CENP-A signal aggregates, as these appeared in some of the images. The resulting segmented regions were excluded from all downstream analysis. Then, centromeric regions were segmented based on CREST signal using the Blob Finder tool. Nuclei were segmented using another implementation of the Blob Finder tool. Finally, centromeric regions were excluded from the nuclear segmentation to yield a non-centromeric chromatin mask, which was used for background correction. Segmentation parameters were kept constant across the conditions. To obtain levels of intensity of CENP-A, average values were taken from the centromeric regions and background correction was performed. For the experiments shown in Figure 3 B-D and Figure 5D-E, images were analysed using a custom Fiji plugin (https://fiji.sc). In short, images were segmented using a Gaussian Mixture Model (GMM). For nuclei, this segmentation was based on DAPI signal, for cytoplasm and background, NCAPH2 signal was used. This robustly differentiates true background from cytoplasmic NCAPH2 signal. All quantifications were performed on non-deconvolved images. For the images in Figure 6B/D/E and Video 1, root tips of 5-day-old *A. thaliana* seedlings were used for live-cell imaging. Samples were placed in glass-bottom dishes and covered with solid medium containing half-strength Murashige and Skoog (MS) salts, 1% (w/v) sucrose, and 1.5% (w/v) agar. Confocal images were acquired using a Leica TCS SP8 inverted confocal microscope equipped with an HC PL APO 63×/1.20 CS2 water-immersion objective. mEGFP and TagRFP-T fluorescence were excited using 488-nm (80% laser power) and 555-nm (20% laser power) lasers, respectively. Emission was detected at 493–550 nm for mEGFP and 577–650 nm for TagRFP-T, with detector gains set to 150 and 100, respectively. Time-lapse images were acquired at 20-s intervals using fourfold line averaging. Image drift was corrected using the StackReg plugin (Rigid Body transformation) in ImageJ version 1.54f.

### Biomolecular fluorescence complementation assay

To generate the BiFC constructs, the cDNAs of the target genes and GUS (used as a negative control) were amplified by PCR using primers containing *attB* sites and cloned into *pDONR223*. The resulting entry clones were subsequently recombined into either pDEST-VYNE(R)GW or pDEST-VYCE(R)GW vectors, as reported previously,^115^ using LR recombination reactions. The resulting constructs were introduced into *Agrobacterium tumefaciens* strain GV3101 (pMP90). For transient expression, *A. tumefaciens* strains carrying different BiFC constructs were mixed with a strain expressing the p19 silencing suppressor and coinfiltrated into leaves of 4- to 5-week-old *Nicotiana benthamiana* plants. Fluorescence signals were monitored at 3 days post-infiltration. Confocal images were acquired using a Leica TCS SP8 inverted confocal microscope equipped with an HC PL APO 20×/0.75 CS2 dry objective. mVenus fluorescence was excited using a 513-nm laser at 5% laser power, and emission was detected between 518 and 574 nm with the detector gain set to 100. Images were acquired using fourfold line averaging.

### Boron Treatment and Phenotypic Analysis

To assess boron sensitivity, half-strength MS medium was supplemented with 2 mM boron. For root growth analysis, 30 seedlings were grown on medium with or without additional boron for 10 days after germination. The seedlings were then photographed, and primary root lengths were measured using ImageJ.

### Statistical analyses

Statistical analyses were performed in R (v4.2.2). For Figures 3C, 3E, 5C and 5E, cell intensities were normalised to the mean of the siGAPDH control within each replicate, averaged per replicate, and replicate means were analysed with a linear model including condition and replicate as a blocking factor. Conditions were compared with Dunnett’s test applied separately for each reference condition. For the correlation analyses presented in Figure 1C and 4A, the R stats package was used and results were plotted using the gplots package and dendrograms were clustered using the Euclidean method. For Figure 6C, CENH3 intensities of individual centromeres were averaged per cell and per root. Root means were compared between genotypes by one-way ANOVA followed by Tukey’s HSD test for all pairwise comparisons using the emmeans package. For Figure 6F, centromere intensities (a.u.) of individual centromeres were compared between conditions using Dunnett’s test, based on a one-way linear model with heteroscedasticity-consistent (HC3) standard errors to account for unequal variances and group sizes. Dunnett’s test was applied separately for each reference group. Individual centromeres from a single experiment were treated as independent observations. For Figure 6G, root lengths were log-transformed and analysed with a linear model including genotype, boron treatment (control or excess boron) and their interaction, using HC3 standard errors. The boron effect per genotype is shown as the ratio of geometric mean root length under excess boron to that in the control (± 95% confidence interval). Boron effects were compared between genotypes using Dunnett-type contrasts of the genotype × treatment interaction, applied separately for each reference genotype. Individual roots from a single experiment were treated as independent observations (n = 30 per genotype and condition). For the analyses described in Figure 6 F-G, the R packages multcomp^116^ and sandwich^117^ were used.

## Acknowledgements

This research was funded by the Oncode Institute, which is partly funded by KWF Kankerbestrijding, by the Japan Society for the Promotion of Science (KAKENHI grant no. 24K09503) to S.K., and this work is part of the research program VICI with project number 016.160.638, which is financed by the Netherlands Organisation for Scientific Research (NWO). We thank Jan Kees van Amerongen for maintaining the computational cluster at the department of Theoretical Biology and Bioinformatics at Utrecht University, as well as for technical support with running AlphaFold3 locally. We thank the Hubrecht Institute facilities for help during the project, especially the Hubrecht Imaging Center and the Facility for Data Analysis and Quantification (Dr. Dimitri Fabrèges) for creating a Fiji plugin for the analysis presented in Figures 3C and Figures 5E, as well as for advice on statistical analysis. We thank all members of the Kops and Snel groups for useful discussions, and in particular Dr. Carlos Sacristan for advice during the initial phases of the project.

## Author contributions

M.W.D.R., B.S., E.C.T. and G.J.P.L.K. conceived and designed the study. M.W.D.R, S.K., C.K. and J.W. developed assays, performed experiments, and analyzed data, with technical and conceptual guidance from B.S., E.C.T. and G.J.P.L.K. M.W.D.R. wrote the original draft of the manuscript with input and editing from B.S., E.C.T. and G.J.P.L.K. S.K., B.S., E.C.T and G.J.P.L.K. secured funding. All authors read and approved the manuscript.

## Figure legends

**Supplementary Figure 1:**
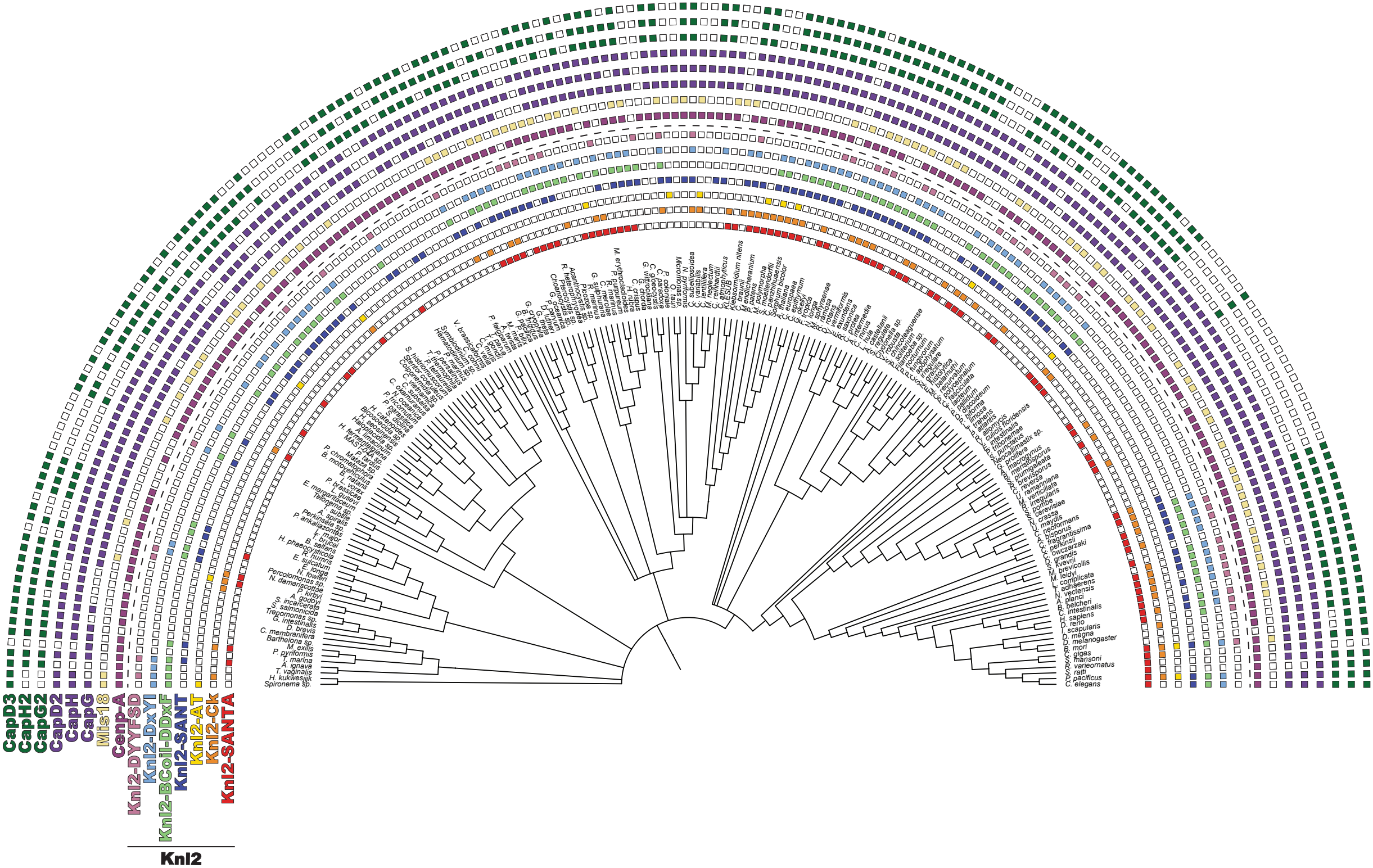
Presence-absence profile of Knl2 features and functional interactors across eukaryotes. Filled-out squares indicate inferred presences of orthologs, white squares indicate inferred absences.

**Supplementary Figure 2:**
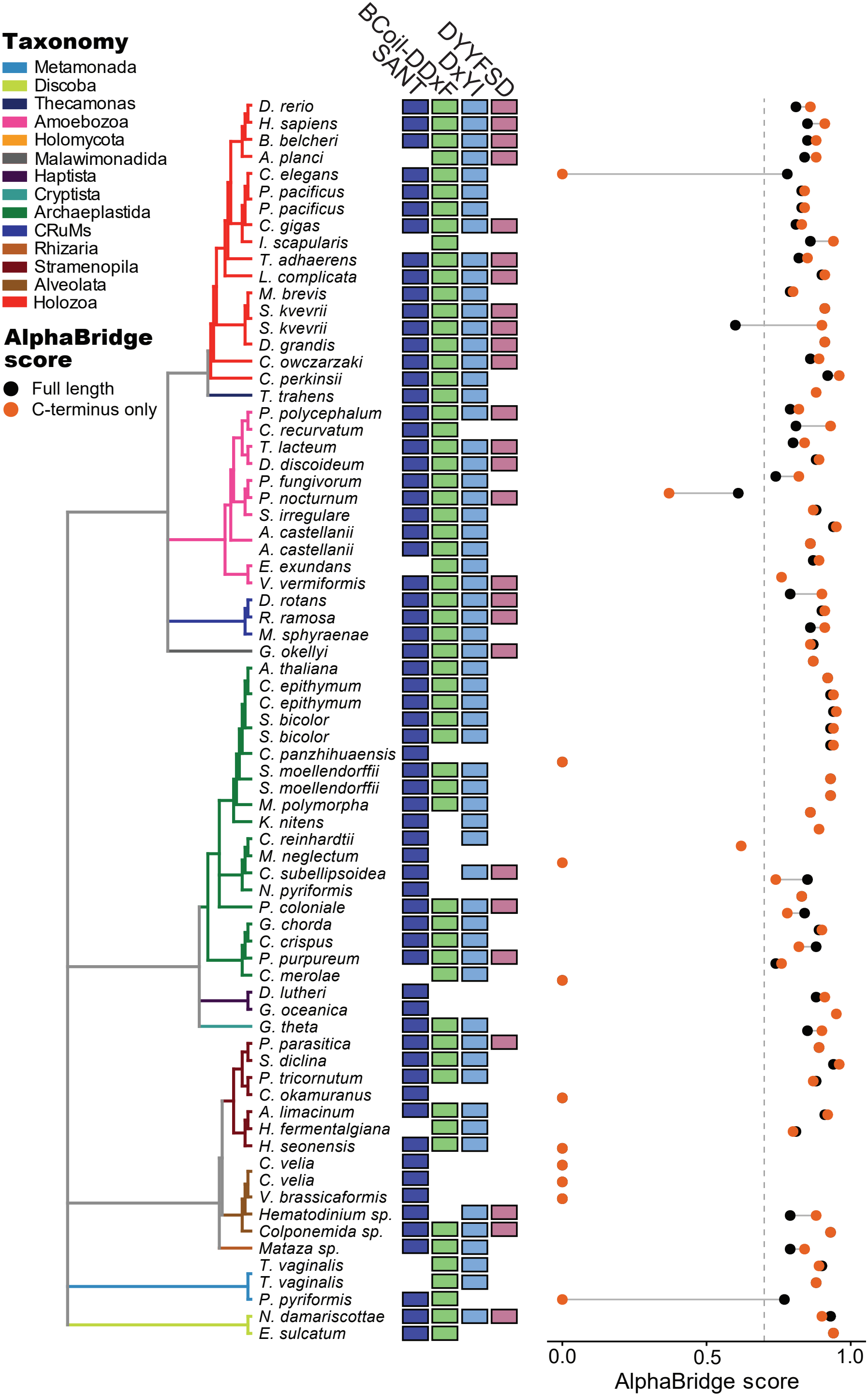
AlphaBridge scores of Knl2-CAPG2 AlphaFold3 cofolds across eukaryotic diversity. Left shows a phylogenetic tree of species for which AlphaFold3 Knl2-CAPG2 co-folds were generated and analysed. Branch colors correspond to species taxonomy as specified by in-figure legend. Structures were predicted with either full length Knl2 orthologs (black dots) or only the C-terminal region (orange dot), specified as 50 residues N-terminal of the start of the first C-terminal conserved feature (SANT/BCoil-DDxF/DxYI/DYYFSD). The dotted vertical line indicates the default AlphaBridge cutoff for predicted interactions (0.7).^54^

**Supplementary Figure 3:**
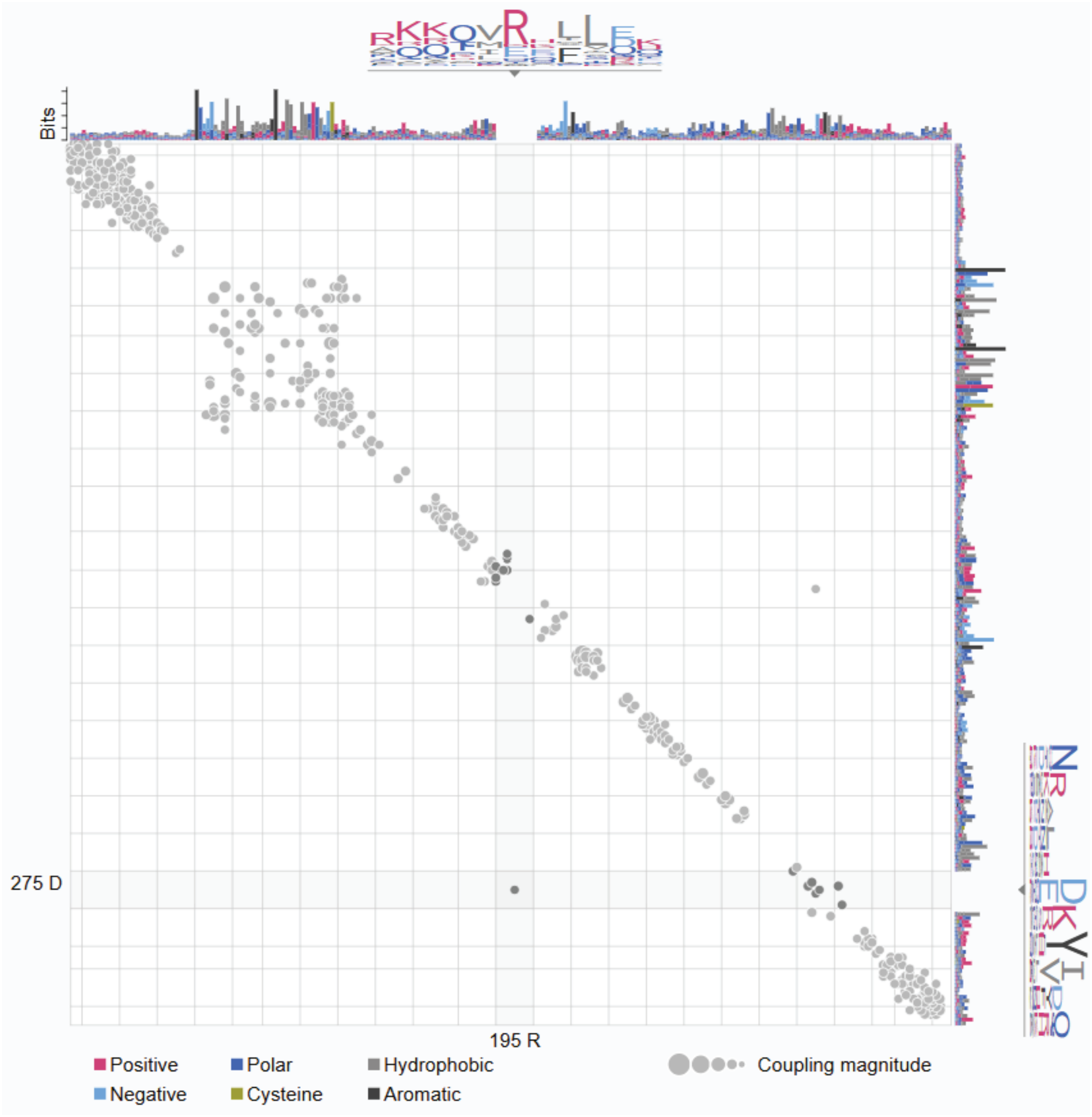
EVcoupling analysis of M18BP1 C-terminal region. EVzoom visualisation of EVcouplings output on human M18BP1 (780-1132 aa). The residues in the highlighted coupling correspond to R975 (195 R) and D1055 (275 D), which are the residues predicted to interact in human M18BP1.

**Supplementary figure 4:**
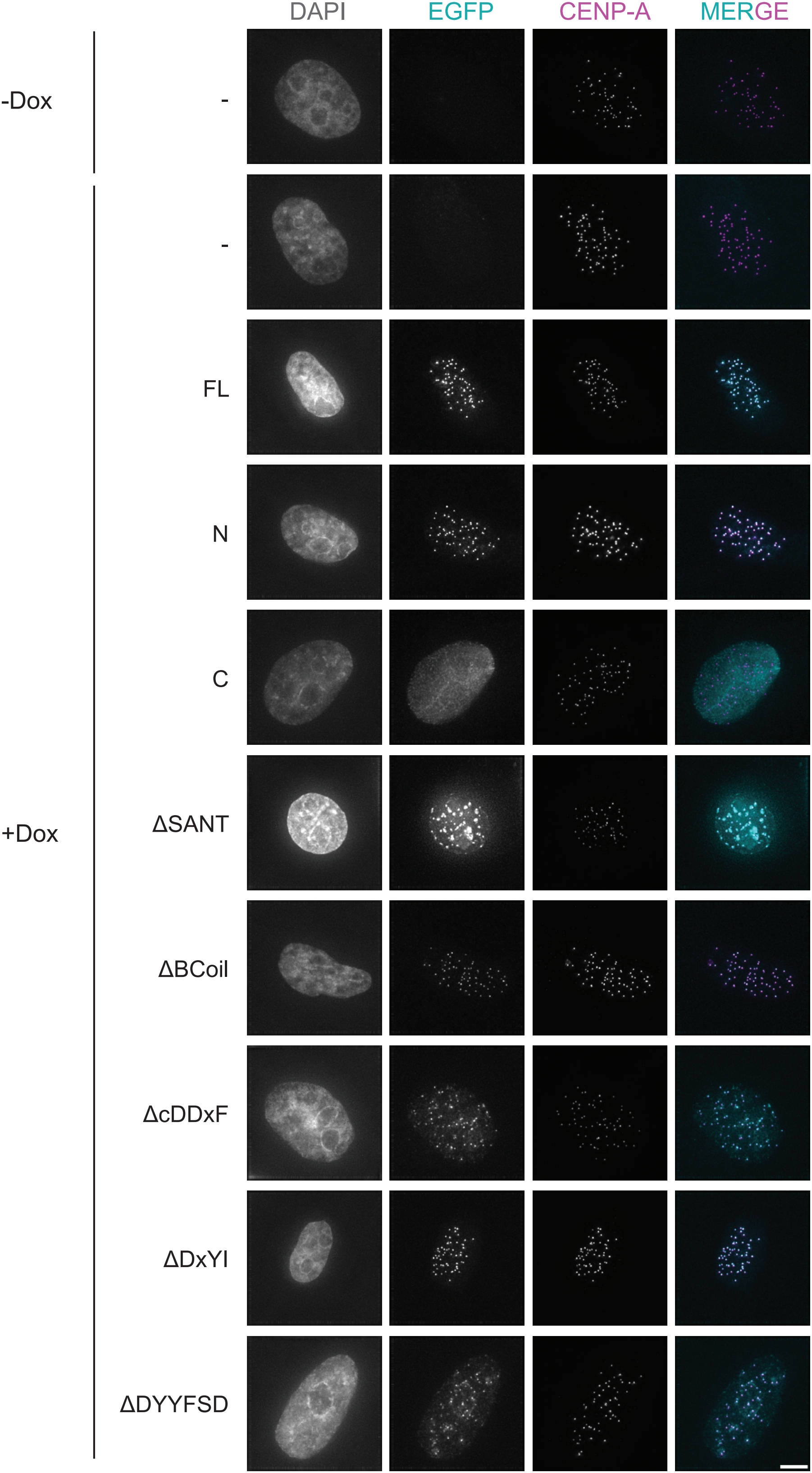
Expression and localisation of EGFP-M18BP1 constructs. Immunofluorescence images of G1 HeLa FlpIn T-REX cells expressing mutants of EGFP-linked M18BP1 as indicated in in-figure text, stained with DAPI (gray), GFP (cyan) and CENP-A (magenta). Merge shows overlay of EGFP and CENP-A. Empty indicates cell lines without construct in FlpIn locus. Cells were treated with doxycycline for 24h prior to fixation. Scale bar: 5 μm.

**Supplementary Figure 5:**
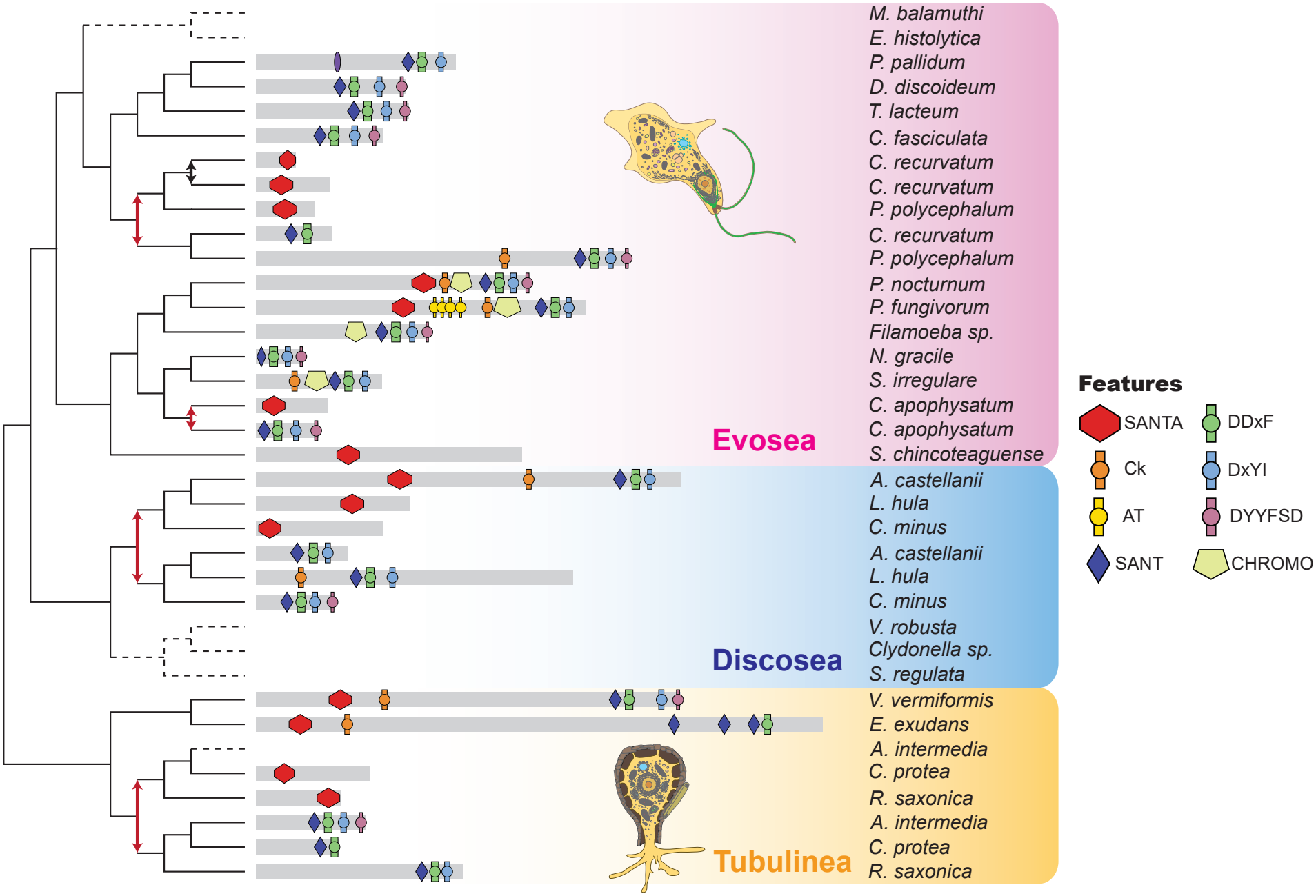
Evolutionary dynamics of Knl2 across amoebozoa. Knl2 architectures in a representative set of amoebozoa shown in a reconciled gene tree. Red arrows indicate cases of duplications leading to complementary paralogs, black arrows other duplications. Drawings of representative species from Keeling & Eglit.^118^

**Supplementary figure 6:**
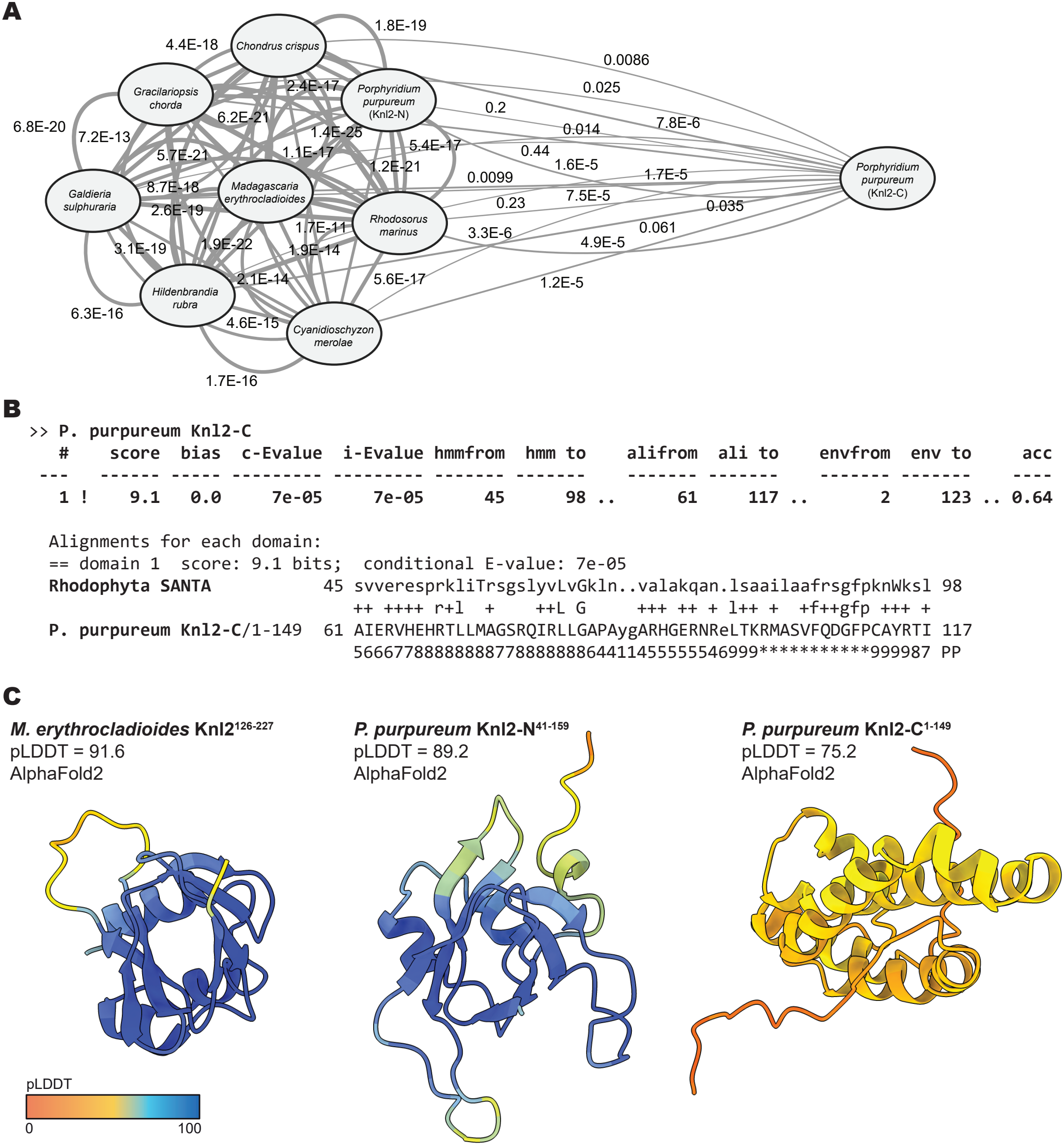
Presence of a pseudo-SANTA domain in N-terminal region of Knl2-C module of Porphyridium purpureum. **A)** Network of reciprocal pairwise HHpred searches of rhodophyta SANTA domains. Edge length and thickness scales with e-values, and representative e-values are plotted together with corresponding edges. **B)** hmmsearch output of bona fide rhodophyta SANTA domains against P. purpureum Knl2-C, indicating the presence of a SANTA-homologous region in the N-terminal region of this protein. **C)** AlphaFold2 predictions of the N-terminal regions of Madagascaria erythrocladioides, P. purpureum Knl2-N and P. purpureum Knl2-C, revealing recognisable SANTA domains for the former two, but not for the latter. Structures are colored on pLDDT as specified by in-figure legend.

**Supplementary Figure 7:**
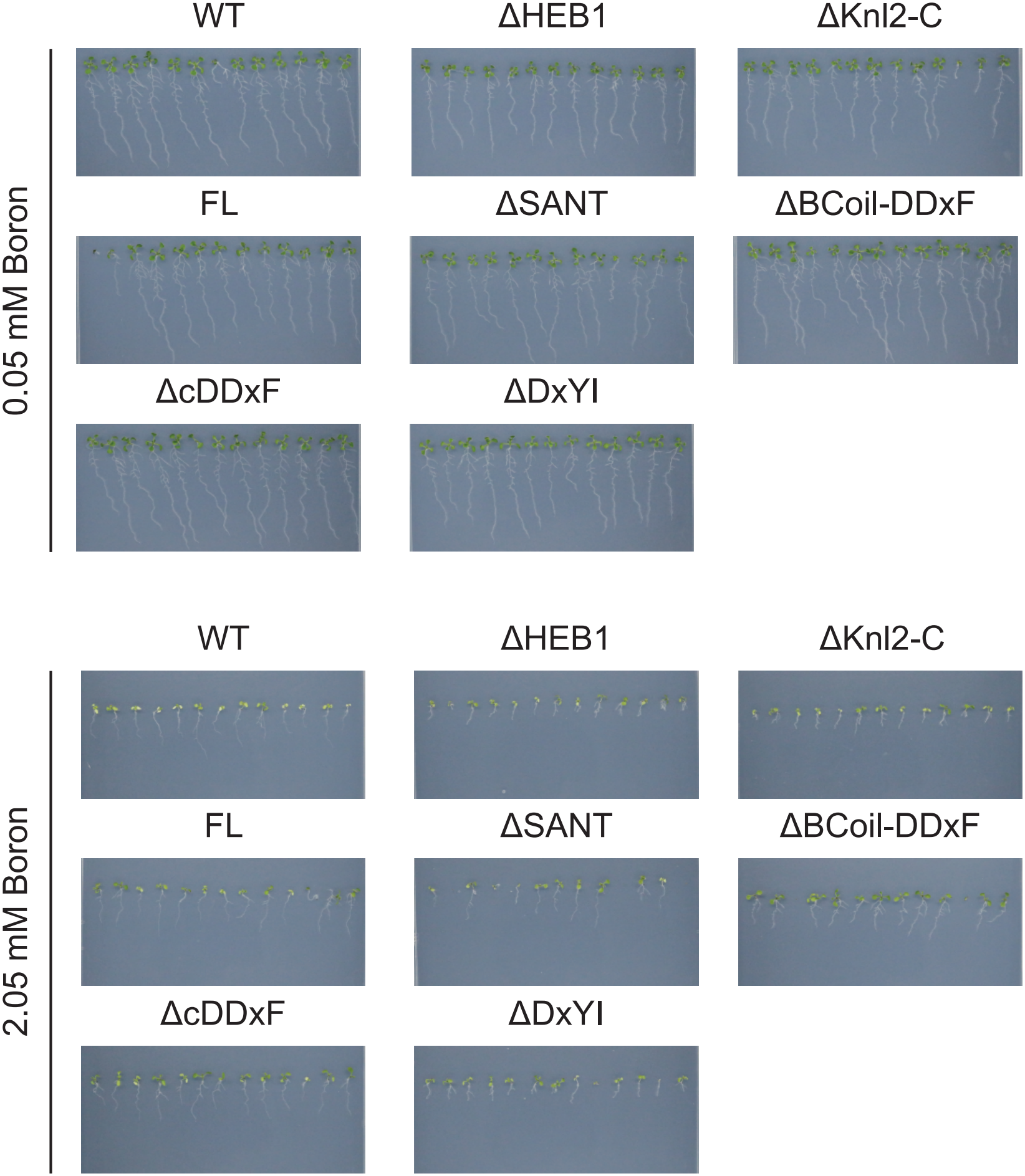
Root lengths of A. thaliana 10-day-old seedlings. Top shows A. thaliana 10-day-old seedling root lengths upon physiological boron exposure (0.05 mM). Bottom shows 10-day-old seedling root lengths upon excess boron exposure (2.05 mM).

**Supplementary Figure 8:**
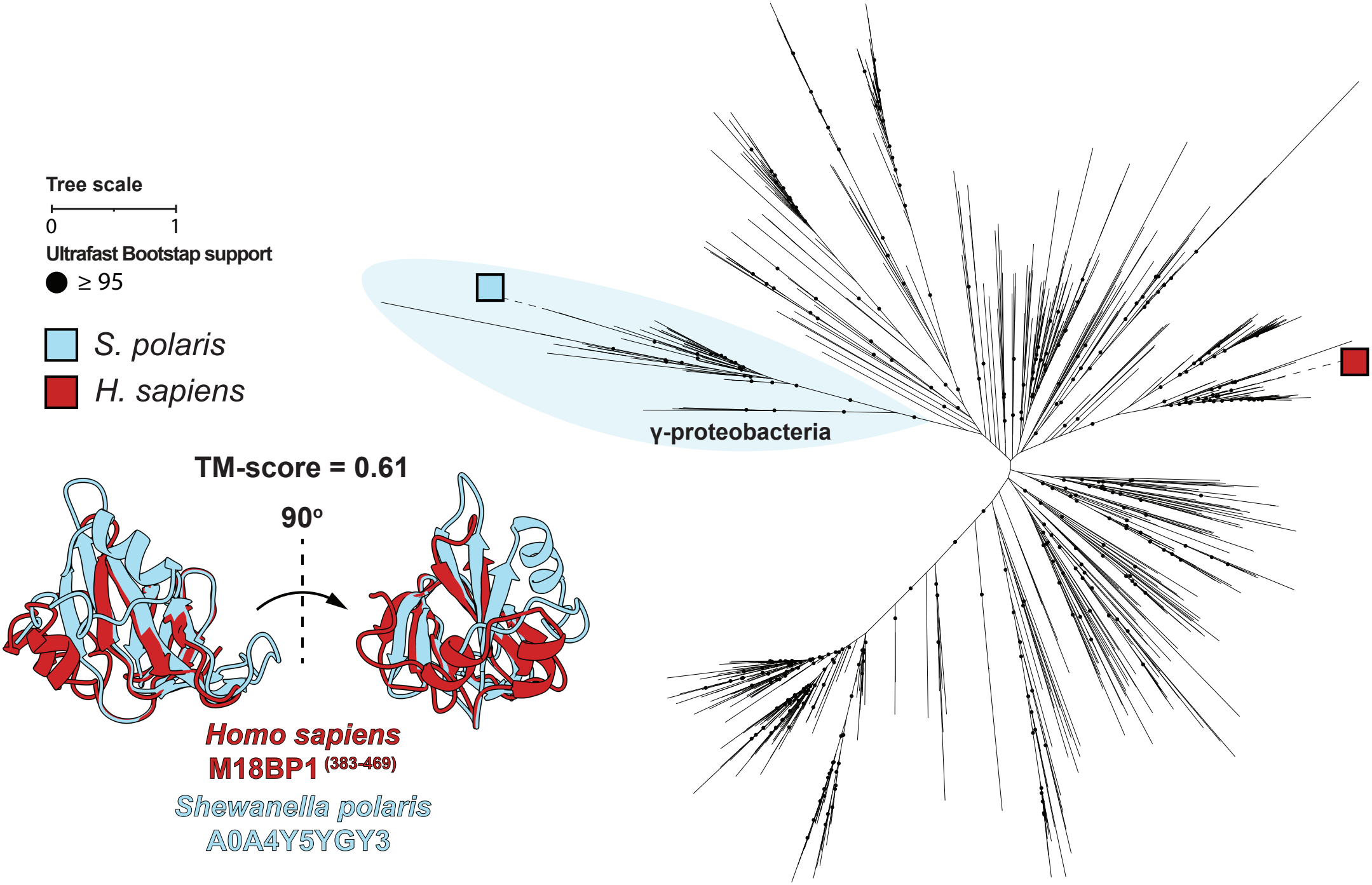
Evolutionary origins of the SANTA domain. Left shows structural alignment of AlphaFold3 models of human M18BP1 SANTA domain and a Shewanella polaris protein (UniProtID: A0A4Y5YGY3), showing significant structural similarity, indicative of homology (TM-score = 0.61)^119^. Right shows a phylogenetic tree of Knl2 SANTA folds and with γ-proteobacterial sequences, the latter are highlighted in light blue. Colored squares indicate the sequences used to predict the folds on the left. The tree was inferred using the WAG+C60 substitution model. HHblits was used to identify SANTA homologs in the UniRef30 database (downloaded 2-1-2026) through 5 iterations and the resulting hits were filtered using ‘-diff 750’.^120^

**Video 1: Live imaging of Knl2-C localisation across A. thaliana M-phase progression in 5-day-old seedling root tip cells.** Knl2-C:EGFP is shown in green, RFP:TUA in magenta. Timings shown above are relative to nuclear envelope breakdown (NEB). Related to Figure 6B. Images were acquired at 20 second intervals.

**Supplementary Table 1: Taxa comprising the eukaryotic proteome dataset used to determine the distributions of orthologs across eukaryotic diversity**

**Supplementary Table 2: Primers used to construct the M18BP1 deletion mutants.**

**Supplementary Text 1: Disparate evolutionary origins of the SANTA and SANT domains**

Considering its bimodular evolutionary dynamics and the congruent separability of its functions, it appears that the Knl2 orthologous group is defined by two independent units that were encoded in a single gene in LECA, but can equally be split into truly separate genes. Given this unusual dynamic, we sought to investigate the evolutionary origins of the two domains that each define a Knl2 module during eukaryogenesis. To reconstruct the origins of the SANTA and SANT domains prior to LECA, we performed domain-specific deep homology searches across all domains of life and coupled these to phylogenetic analysis.

Interestingly, for the SANTA domain, we could not find homologous domains in any other conserved eukaryotic gene. Instead, we found an uncharacterised but conserved fold in γ-proteobacteria with strong sequence- and structural similarity to the Knl2 SANTA domain (Supplementary Figure 8). This fold corresponds to the PFAM domain of unknown function DUF6957. Our phylogenetic reconstruction of these sequences together with Knl2 SANTA sequences shows that the SANTA fold was possibly inherited by an ancestral eukaryote via horizontal gene transfer from γ-proteobacteria (Supplementary Figure 8), and indeed, γ-proteobacteria had a contribution to eukaryogenesis.^121^ Of note, the γ-proteobacterial sequences we obtained in our searches all come from marine, predominantly benthic species, which may reflect the habitat of the donor species of the SANTA fold. This is also a plausible habitat for eukaryogenesis, since early eukaryotes were recently inferred to be restricted to benthic environments.^122^ None of these SANTA homologs contained a SANT domain, implying that the SANT domain has an independent evolutionary origin. Indeed, our searches for homologs of the Knl2 SANT domain yielded hits on the SANT domains from other eukaryotic proteins, such as orthologs of snRNA-activating protein complex subunit 4 (SNAPC4) and from DnaJ homolog subfamily C 1 and 2 (DNAJC1/2). These observations point to a scenario in which the LECA Knl2 was the result of a fusion between a horizontally inherited fold from γ-proteobacteria and a paralog of SNAPC4 and/or DNAJC1/2.

## REFERENCES

1. Koshland, D., and Strunnikov, A. (1996). Mitotic chromosome condensation. Annu. Rev. Cell Dev. Biol. 12, 305–333. 10.1146/annurev.cellbio.12.1.305.

2. Haarhuis, J.H.I., Elbatsh, A.M.O., and Rowland, B.D. (2014). Cohesin and its regulation: on the logic of X-shaped chromosomes. Dev. Cell 31, 7–18. 10.1016/j.devcel.2014.09.010.

3. Swedlow, J.R., and Hirano, T. (2003). The making of the mitotic chromosome: modern insights into classical questions. Mol. Cell 11, 557–569. 10.1016/s1097-2765(03)00103-5.

4. Paulson, J.R., Hudson, D.F., Cisneros-Soberanis, F., and Earnshaw, W.C. (2021). Mitotic chromosomes. Semin. Cell Dev. Biol. 117, 7–29. 10.1016/j.semcdb.2021.03.014.

5. Beseda, T., Cápal, P., Kubalová, I., Schubert, V., Doležel, J., and Šimková, H. (2020). Mitotic chromosome organization: General rules meet species-specific variability. Comput. Struct. Biotechnol. J. 18, 1311–1319. 10.1016/j.csbj.2020.01.006.

6. Hirota, T., Gerlich, D., Koch, B., Ellenberg, J., and Peters, J.-M. (2004). Distinct functions of condensin I and II in mitotic chromosome assembly. J. Cell Sci. 117, 6435–6445. 10.1242/jcs.01604.

7. Hirano, T. (2025). Mitotic genome folding. J. Cell Biol. 224, e202504075. 10.1083/jcb.202504075.

8. Samejima, K., Gibcus, J.H., Abraham, S., Cisneros-Soberanis, F., Samejima, I., Beckett, A.J., Pučeková, N., Abad, M.A., Spanos, C., Medina-Pritchard, B., et al. (2025). Rules of engagement for condensins and cohesins guide mitotic chromosome formation. Science 388, eadq1709. 10.1126/science.adq1709.

9. Gibcus, J.H., Samejima, K., Goloborodko, A., Samejima, I., Naumova, N., Nuebler, J., Kanemaki, M.T., Xie, L., Paulson, J.R., Earnshaw, W.C., et al. (2018). A pathway for mitotic chromosome formation. Science 359, eaao6135. 10.1126/science.aao6135.

10. Palmer, D.K., O’Day, K., Wener, M.H., Andrews, B.S., and Margolis, R.L. (1987). A 17-kD centromere protein (CENP-A) copurifies with nucleosome core particles and with histones. J. Cell Biol. 104, 805–815. 10.1083/jcb.104.4.805.

11. Earnshaw, W.C., and Rothfield, N. (1985). Identification of a family of human centromere proteins using autoimmune sera from patients with scleroderma. Chromosoma 91, 313–321. 10.1007/BF00328227.

12. Kingwell, B., and Rattner, J.B. (1987). Mammalian kinetochore/centromere composition: a 50 kDa antigen is present in the mammalian kinetochore/centromere. Chromosoma 95, 403–407. 10.1007/BF00333991.

13. Palmer, D.K., O’Day, K., Trong, H.L., Charbonneau, H., and Margolis, R.L. (1991). Purification of the centromere-specific protein CENP-A and demonstration that it is a distinctive histone. Proc. Natl. Acad. Sci. U. S. A. 88, 3734–3738. 10.1073/pnas.88.9.3734.

14. Andrade Ruiz, L., Kops, G.J.P.L., and Sacristan, C. (2024). Vertebrate centromere architecture: from chromatin threads to functional structures. Chromosoma 133, 169–181. 10.1007/s00412-024-00823-z.

15. Cheeseman, I.M. (2014). The kinetochore. Cold Spring Harb. Perspect. Biol. 6, a015826. 10.1101/cshperspect.a015826.

16. Fukagawa, T., and Earnshaw, W.C. (2014). The centromere: chromatin foundation for the kinetochore machinery. Dev. Cell 30, 496–508. 10.1016/j.devcel.2014.08.016.

17. Gao, S., Oshima, K.K., Chuang, S.-C., Loftus, M., Potapova, T.A., Montanari, A., Gordon, D.S., Yang, Z., Human Genome Structural Variation Consortium, Human Pangenome Reference Consortium, et al. (2026). A global view of human centromere variation and evolution. Nature. 10.1038/s41586-026-10841-9.

18. Naish, M., and Henderson, I.R. (2024). The structure, function, and evolution of plant centromeres. Genome Res. 34, 161–178. 10.1101/gr.278409.123.

19. Logsdon, G.A., Rozanski, A.N., Ryabov, F., Potapova, T., Shepelev, V.A., Catacchio, C.R., Porubsky, D., Mao, Y., Yoo, D., Rautiainen, M., et al. (2024). The variation and evolution of complete human centromeres. Nature 629, 136–145. 10.1038/s41586-024-07278-3.

20. Suzuki, Y., Myers, E.W., and Morishita, S. (2020). Rapid and ongoing evolution of repetitive sequence structures in human centromeres. Sci. Adv. 6, eabd9230. 10.1126/sciadv.abd9230.

21. Henikoff, S., Ahmad, K., and Malik, H.S. (2001). The centromere paradox: stable inheritance with rapidly evolving DNA. Science 293, 1098–1102. 10.1126/science.1062939.

22. Włodzimierz, P., Perez-Roman, E., Gonzalez Isa, J., Hong, M., Zhang, M., Oliveira, L., Jenike, K., Burns, R., Sierra, P., Heuberger, M., et al. (2026). An atlas of eukaryotic centromere architecture reveals recurrent evolutionary dynamics. bioRxiv, 2026.09.17.752431. 10.64898/2026.09.17.752431.

23. Dudka, D., Nguyen, A.L., Boese, K.G., Marescal, O., Akins, R.B., Black, B.E., Cheeseman, I.M., and Lampson, M.A. (2025). Adaptive evolution of CENP-T modulates centromere binding. Curr. Biol. CB 35, 1012–1022.e5. 10.1016/j.cub.2025.01.017.

24. Malik, H.S., and Henikoff, S. (2001). Adaptive evolution of Cid, a centromere-specific histone in Drosophila. Genetics 157, 1293–1298. 10.1093/genetics/157.3.1293.

25. Healey, H.M., Gomez, L.E., Sheikh, S.I., Camel, B.R., Forbes, A.A., Sterner, K.N., and Beck, E.A. (2026). Assessing positive selection in centromere-associated kinetochore proteins across Metazoan groups. Preprint at bioRxiv: The Preprint Server for Biology, 10.64898/2026.02.13.705784 https://doi.org/10.64898/2026.02.13.705784.

26. van Hooff, J.J., Tromer, E., van Wijk, L.M., Snel, B., and Kops, G.J. (2017). Evolutionary dynamics of the kinetochore network in eukaryotes as revealed by comparative genomics. EMBO Rep. 18, 1559–1571. 10.15252/embr.201744102.

27. Drinnenberg, I.A., Henikoff, S., and Malik, H.S. (2016). Evolutionary Turnover of Kinetochore Proteins: A Ship of Theseus? Trends Cell Biol. 26, 498–510. 10.1016/j.tcb.2016.01.005.

28. Arora, U.P., and Dumont, B.L. (2024). Molecular evolution of the mammalian kinetochore complex. Preprint at bioRxiv: The Preprint Server for Biology, 10.1101/2024.06.27.600994 https://doi.org/10.1101/2024.06.27.600994.

29. Tromer, E.C., van Hooff, J.J.E., Kops, G.J.P.L., and Snel, B. (2019). Mosaic origin of the eukaryotic kinetochore. Proc. Natl. Acad. Sci. U. S. A. 116, 12873–12882. 10.1073/pnas.1821945116.

30. Hollis, J.A., Stonick, J.A., Topalidou, I., Young, J.M., Moens, C.B., Lehrbach, N.J., Campbell, M.G., and Malik, H.S. (2026). Remote homology and functional genetics unmask deeply preserved Scm3/HJURP orthologs in metazoans. Sci. Adv. 12, eaeg5356. 10.1126/sciadv.aeg5356.

31. Talbert, P.B., Bryson, T.D., and Henikoff, S. (2004). Adaptive evolution of centromere proteins in plants and animals. J. Biol. 3, 18. 10.1186/jbiol11.

32. van Hooff, J.J.E., Raas, M.W.D., Tromer, E.C., and Eme, L. (2025). Repeated duplications and losses shaped SMC complex evolution from archaeal ancestors to modern eukaryotes. Cell Rep. 44, 115855. 10.1016/j.celrep.2025.115855.

33. Akiyoshi, B., and Gull, K. (2014). Discovery of unconventional kinetochores in kinetoplastids. Cell 156, 1247–1258. 10.1016/j.cell.2014.01.049.

34. Ali, E.I., Raas, M.W.D., Rooijen, L.E. van, Alcaraz, P.S., Vos, H.R., Tromer, E.C., Snel, B., and Kops, G.J.P.L. (2025). Unconventional components complement the cryptic kinetochore of the ciliate Tetrahymena thermophila. Preprint at bioRxiv, 10.1101/2025.11.28.691167 https://doi.org/10.1101/2025.11.28.691167.

35. Benz, C., Raas, M.W.D., Tripathi, P., Faktorová, D., Tromer, E.C., Akiyoshi, B., and Lukeš, J. On the possibility of yet a third kinetochore system in the protist phylum Euglenozoa. mBio 15, e02936–24. 10.1128/mbio.02936-24.

36. Costas, E., and Goyanes, V. (2005). Architecture and evolution of dinoflagellate chromosomes: an enigmatic origin. Cytogenet. Genome Res. 109, 268–275. 10.1159/000082409.

37. Akiyoshi, B., Faktorová, D., and Lukeš, J. Discovery of unique mitotic mechanisms in Paradiplonema papillatum. Open Biol. 15, 250096. 10.1098/rsob.250096.

38. Sigee, D.C. (1986). The Dinoflagellate Chromosome. In Advances in Botanical Research, J. A. Callow, ed. (Academic Press), pp. 205–264. 10.1016/S0065-2296(08)60195-0.

39. Triemer, R.E., and Ott, D.W. (1990). Ultrastructure of Diplonema ambulator larsen & patterson (euglenozoa) and its relationship to Isonema. Eur. J. Protistol. 25, 316–320. 10.1016/S0932-4739(11)80123-9.

40. Triemer, R.E. (1992). Ultrastructure of mitosis in *Diplonema ambulator* larsen and patterson (euglenozoa). Eur. J. Protistol. 28, 398–404. 10.1016/S0932-4739(11)80003-9.

41. Almeida, A.C., Rocha, H., Raas, M.W.D., Witte, H., Sommer, R.J., Snel, B., Kops, G.J.P.L., Gassmann, R., and Maiato, H. (2024). An evolutionary perspective on the relationship between kinetochore size and CENP-E dependence for chromosome alignment. J. Cell Sci. 137, jcs263466. 10.1242/jcs.263466.

42. Senaratne, A.P., Cortes-Silva, N., and Drinnenberg, I.A. (2022). Evolution of holocentric chromosomes: Drivers, diversity, and deterrents. Semin. Cell Dev. Biol. 127, 90–99. 10.1016/j.semcdb.2022.01.003.

43. Melters, D.P., Paliulis, L.V., Korf, I.F., and Chan, S.W.L. (2012). Holocentric chromosomes: convergent evolution, meiotic adaptations, and genomic analysis. Chromosome Res. Int. J. Mol. Supramol. Evol. Asp. Chromosome Biol. 20, 579–593. 10.1007/s10577-012-9292-1.

44. Maddox, P.S., Hyndman, F., Monen, J., Oegema, K., and Desai, A. (2007). Functional genomics identifies a Myb domain-containing protein family required for assembly of CENP-A chromatin. J. Cell Biol. 176, 757–763. 10.1083/jcb.200701065.

45. Fujita, Y., Hayashi, T., Kiyomitsu, T., Toyoda, Y., Kokubu, A., Obuse, C., and Yanagida, M. (2007). Priming of centromere for CENP-A recruitment by human hMis18alpha, hMis18beta, and M18BP1. Dev. Cell 12, 17–30. 10.1016/j.devcel.2006.11.002.

46. Borsellini, A., Conti, D., Cutts, E.E., Harris, R.J., Walstein, K., Graziadei, A., Cecatiello, V., Aarts, T.F., Xie, R., Mazouzi, A., et al. (2025). Condensin II activation by M18BP1. Mol. Cell 85, 2688–2700.e11. 10.1016/j.molcel.2025.06.014.

47. Borsellini, A., Chamera, S., Cecatiello, V., Andrecka, J., and Vannini, A. (2026). Mechanism of M18BP1-mediated activation of condensin II for mitotic DNA compaction. Nat. Struct. Mol. Biol. 33, 1666–1675. 10.1038/s41594-026-01902-8.

48. Tetiker, D., Samejima, K., Li, Y., Schaumann, D., Barford, D., Aragon, L., Earnshaw, W.C., Cutts, E.E., Kim, E., and Muir, K.W. (2026). A bipartite mechanism for condensin II activation in mitosis. bioRxiv, 2026.02.02.703380. 10.64898/2026.02.02.703380.

49. Rowley, G., and Jansen, L.E.T. (2025). A brief historical perspective on cell cycle control of CENP-A assembly and inheritance. Chromosome Res. 33, 15. 10.1007/s10577-025-09774-2.

50. Silva, M.C.C., Bodor, D.L., Stellfox, M.E., Martins, N.M.C., Hochegger, H., Foltz, D.R., and Jansen, L.E.T. (2012). Cdk activity couples epigenetic centromere inheritance to cell cycle progression. Dev. Cell 22, 52–63. 10.1016/j.devcel.2011.10.014.

51. Hemmerich, P., Weidtkamp-Peters, S., Hoischen, C., Schmiedeberg, L., Erliandri, I., and Diekmann, S. (2008). Dynamics of inner kinetochore assembly and maintenance in living cells. J. Cell Biol. 180, 1101–1114. 10.1083/jcb.200710052.

52. Sandmann, M., Talbert, P., Demidov, D., Kuhlmann, M., Rutten, T., Conrad, U., and Lermontova, I. (2017). Targeting of Arabidopsis KNL2 to Centromeres Depends on the Conserved CENPC-k Motif in Its C Terminus. Plant Cell 29, 144–155. 10.1105/tpc.16.00720.

53. Pellegrini, M., Marcotte, E.M., Thompson, M.J., Eisenberg, D., and Yeates, T.O. (1999). Assigning protein functions by comparative genome analysis: protein phylogenetic profiles. Proc. Natl. Acad. Sci. U. S. A. 96, 4285–4288. 10.1073/pnas.96.8.4285.

54. Álvarez-Salmoral, D., Borza, R., Maiella, C., Kwee, B.P.Y., Xie, R., Joosten, R.P., Hekkelman, M.L., and Perrakis, A. (2026). AlphaBridge: Tools for the analysis of predicted biomolecular complexes. Structure 34, 1561–1571.e5. 10.1016/j.str.2026.08.011.

55. Stellfox, M.E., Nardi, I.K., Knippler, C.M., and Foltz, D.R. (2016). Differential Binding Partners of the Mis18α/β YIPPEE Domains Regulate Mis18 Complex Recruitment to Centromeres. Cell Rep. 15, 2127–2135. 10.1016/j.celrep.2016.05.004.

56. Lermontova, I., Kuhlmann, M., Friedel, S., Rutten, T., Heckmann, S., Sandmann, M., Demidov, D., Schubert, V., and Schubert, I. (2013). Arabidopsis kinetochore null2 is an upstream component for centromeric histone H3 variant cenH3 deposition at centromeres. Plant Cell 25, 3389–3404. 10.1105/tpc.113.114736.

57. Yalagapati, S.P., Ahmadli, U., Sinha, A., Kalidass, M., Dabravolski, S., Zuo, S., Yadala, R., Rutten, T., Talbert, P., Berr, A., et al. (2025). Centromeric localization of αKNL2 and CENP-C proteins in plants depends on their centromere-targeting domain and DNA-binding regions. Nucleic Acids Res. 53, gkae1242. 10.1093/nar/gkae1242.

58. Zuo, S., Yadala, R., Yang, F., Talbert, P., Fuchs, J., Schubert, V., Ahmadli, U., Rutten, T., Pecinka, A., Lysak, M.A., et al. (2022). Recurrent Plant-Specific Duplications of KNL2 and Its Conserved Function as a Kinetochore Assembly Factor. Mol. Biol. Evol. 39, msac123. 10.1093/molbev/msac123.

59. Yadala, R., Camara, A.S., Yalagapati, S.P., Vaculíková, J., Králová, B., Jaroschinsky, P., Meitzel, T., Ariyoshi, M., Fukagawa, T., Potesil, D., et al. (2026). Structural basis of βKNL2 centromeric targeting mechanism and its role in plant-specific kinetochore assembly. Nucleic Acids Res. 54, gkag605. 10.1093/nar/gkag605.

60. Kalidass, M., Vaculíková, J., Chandra, J.R., Králová, B., Jarubula, V.G., Kara Öztürk, S.D., Demidov, D., Schubert, V., Potesil, D., Palecek, J.J., et al. (2026). The C-terminal SUMOylation-dependent regulation of αKNL2 governs its centromere targeting and interaction with CENH3. Plant Commun. 7, 101617. 10.1016/j.xplc.2025.101617.

61. Kalidass, M., Jarubula, V.G., Ratnikava, M., Chandra, J.R., Le Goff, S., Probst, A.V., Esposito, S., Grasser, K.D., Bruckmann, A., Gagneux, J.F., et al. (2025). Ubiquitin-dependent proteolysis of KNL2 driven by APC/CCDC20 is critical for centromere integrity and mitotic fidelity. Plant Cell 37, koaf164. 10.1093/plcell/koaf164.

62. Neumann, P., Oliveira, L., Jang, T.-S., Novák, P., Koblížková, A., Schubert, V., Houben, A., and Macas, J. (2023). Disruption of the standard kinetochore in holocentric Cuscuta species. Proc. Natl. Acad. Sci. U. S. A. 120, e2300877120. 10.1073/pnas.2300877120.

63. Jiang, H., Ariyoshi, M., Hori, T., Watanabe, R., Makino, F., Namba, K., and Fukagawa, T. (2023). The cryo-EM structure of the CENP-A nucleosome in complex with ggKNL2. EMBO J. 42, e111965. 10.15252/embj.2022111965.

64. Sakamoto, T., Inui, Y.T., Uraguchi, S., Yoshizumi, T., Matsunaga, S., Mastui, M., Umeda, M., Fukui, K., and Fujiwara, T. (2011). Condensin II alleviates DNA damage and is essential for tolerance of boron overload stress in Arabidopsis. Plant Cell 23, 3533–3546. 10.1105/tpc.111.086314.

65. Force, A., Lynch, M., Pickett, F.B., Amores, A., Yan, Y.L., and Postlethwait, J. (1999). Preservation of duplicate genes by complementary, degenerative mutations. Genetics 151, 1531–1545. 10.1093/genetics/151.4.1531.

66. Amemiya, C.T. (2026). The duplication-degeneration-complementation model: A seminal framework for evolutionary retention of duplicated genes. Dev. Biol. 537, 49–52. 10.1016/j.ydbio.2026.06.006.

67. Subramanian, L., Toda, N.R.T., Rappsilber, J., and Allshire, R.C. (2014). Eic1 links Mis18 with the CCAN/Mis6/Ctf19 complex to promote CENP-A assembly. Open Biol. 4, 140043. 10.1098/rsob.140043.

68. Hoencamp, C., Dudchenko, O., Elbatsh, A.M.O., Brahmachari, S., Raaijmakers, J.A., van Schaik, T., Sedeño Cacciatore, Á., Contessoto, V.G., van Heesbeen, R.G.H.P., van den Broek, B., et al. (2021). 3D genomics across the tree of life reveals condensin II as a determinant of architecture type. Science 372, 984–989. 10.1126/science.abe2218.

69. Torres, D.E., Reckard, A.T., Klocko, A.D., and Seidl, M.F. (2023). Nuclear genome organization in fungi: from gene folding to Rabl chromosomes. FEMS Microbiol. Rev. 47, fuad021. 10.1093/femsre/fuad021.

70. Laigle, A., Cornet, C., Mohan, A.V., Baril, T., and Croll, D. (2026). Comparative analyses reveal rapid turnover and emergence of transitory 3D genome architectures in the fungal kingdom. Preprint at bioRxiv, 10.64898/2026.07.21.739809 https://doi.org/10.64898/2026.07.21.739809.

71. Ali, A., Kuan, C., Chen, T.-C., Hung, F.-Y., Lin, P.-Y., Lee, D.H., Lin, G.-J., Lee, H.-C., Yang, S.-L., Feng, Y.-R., et al. (2026). HOMEODOMAIN-LIKE shapes chromatin architecture and rewires leaf epidermal patterns. Nat. Commun. 17, 10062. 10.1038/s41467-026-76911-8.

72. Zhang, W., Lee, H.-R., Koo, D.-H., and Jiang, J. (2008). Epigenetic modification of centromeric chromatin: hypomethylation of DNA sequences in the CENH3-associated chromatin in Arabidopsis thaliana and maize. Plant Cell 20, 25–34. 10.1105/tpc.107.057083.

73. Bernatavichute, Y.V., Zhang, X., Cokus, S., Pellegrini, M., and Jacobsen, S.E. (2008). Genome-wide association of histone H3 lysine nine methylation with CHG DNA methylation in Arabidopsis thaliana. PloS One 3, e3156. 10.1371/journal.pone.0003156.

74. Carty, B.L., Dubocanin, D., Murillo-Pineda, M., Dumont, M., Volpe, E., Mikulski, P., Humes, J., Whittingham, O., Fachinetti, D., Giunta, S., et al. (2026). Heterochromatin boundaries maintain centromere position, size and number. Nat. Struct. Mol. Biol. 33, 220–234. 10.1038/s41594-025-01706-2.

75. Ohzeki, J.-I., Shono, N., Otake, K., Martins, N.M.C., Kugou, K., Kimura, H., Nagase, T., Larionov, V., Earnshaw, W.C., and Masumoto, H. (2016). KAT7/HBO1/MYST2 Regulates CENP-A Chromatin Assembly by Antagonizing Suv39h1-Mediated Centromere Inactivation. Dev. Cell 37, 413–427. 10.1016/j.devcel.2016.05.006.

76. Eissenberg, J.C. (2012). Structural biology of the chromodomain: form and function. Gene 496, 69–78. 10.1016/j.gene.2012.01.003.

77. Wijchers, P.J., Geeven, G., Eyres, M., Bergsma, A.J., Janssen, M., Verstegen, M., Zhu, Y., Schell, Y., Vermeulen, C., de Wit, E., et al. (2015). Characterization and dynamics of pericentromere-associated domains in mice. Genome Res. 25, 958–969. 10.1101/gr.186643.114.

78. Kabi, M., and Filion, G.J. (2021). Heterochromatin: did H3K9 methylation evolve to tame transposons? Genome Biol. 22, 325. 10.1186/s13059-021-02550-5.

79. Almeida, M.V., Vernaz, G., Putman, A.L.K., and Miska, E.A. (2022). Taming transposable elements in vertebrates: from epigenetic silencing to domestication. Trends Genet. TIG 38, 529–553. 10.1016/j.tig.2022.02.009.

80. Frapporti, A., Miró Pina, C., Arnaiz, O., Holoch, D., Kawaguchi, T., Humbert, A., Eleftheriou, E., Lombard, B., Loew, D., Sperling, L., et al. (2019). The Polycomb protein Ezl1 mediates H3K9 and H3K27 methylation to repress transposable elements in Paramecium. Nat. Commun. 10, 2710. 10.1038/s41467-019-10648-5.

81. Liu, X., Yu, C.-W., Duan, J., Luo, M., Wang, K., Tian, G., Cui, Y., and Wu, K. (2012). HDA6 directly interacts with DNA methyltransferase MET1 and maintains transposable element silencing in Arabidopsis. Plant Physiol. 158, 119–129. 10.1104/pp.111.184275.

82. Wang, J., Blevins, T., Podicheti, R., Haag, J.R., Tan, E.H., Wang, F., and Pikaard, C.S. (2017). Mutation of Arabidopsis SMC4 identifies condensin as a corepressor of pericentromeric transposons and conditionally expressed genes. Genes Dev. 31, 1601–1614. 10.1101/gad.301499.117.

83. Schuster, A.T., Sarvepalli, K., Murphy, E.A., and Longworth, M.S. (2013). Condensin II subunit dCAP-D3 restricts retrotransposon mobilization in Drosophila somatic cells. PLoS Genet. 9, e1003879. 10.1371/journal.pgen.1003879.

84. Crawford, B.I., Talley, M.J., Russman, J., Riddle, J., Torres, S., Williams, T., and Longworth, M.S. (2024). Condensin-mediated restriction of retrotransposable elements facilitates brain development in Drosophila melanogaster. Nat. Commun. 15, 2716. 10.1038/s41467-024-47042-9.

85. Liu, D., Wang, M., Gent, J.I., Sun, P., Dawe, R.K., and Umen, J. (2025). Two CENH3 paralogs in the green alga Chlamydomonas reinhardtii have a redundantly essential function and associate with ZeppL-LINE1 elements. Plant J. Cell Mol. Biol. 122, e70153. 10.1111/tpj.70153.

86. Glöckner, G., and Heidel, A.J. (2009). Centromere sequence and dynamics in Dictyostelium discoideum. Nucleic Acids Res. 37, 1809–1816. 10.1093/nar/gkp017.

87. Fang, Y., Coelho, M.A., Shu, H., Schotanus, K., Thimmappa, B.C., Yadav, V., Chen, H., Malc, E.P., Wang, J., Mieczkowski, P.A., et al. (2020). Long transposon-rich centromeres in an oomycete reveal divergence of centromere features in Stramenopila-Alveolata-Rhizaria lineages. PLoS Genet. 16, e1008646. 10.1371/journal.pgen.1008646.

88. Bellini, N.K., Nachtigall, P.G., de Lima, P.L.C., de Sousa Silva, H.G., da Silva Pires, D., de Souza, V.C., Rabuffo, C., de Carvalho, D.B., Feno, Y.M., de Araujo Lima, A.P.C., et al. (2026). First genome-wide centromere map of Trypanosoma cruzi suggests linear and 3D compartment boundaries and spatial clustering. BMC Genomics 27, 707. 10.1186/s12864-026-13072-4.

89. Lermontova, I., Schubert, V., Fuchs, J., Klatte, S., Macas, J., and Schubert, I. (2006). Loading of Arabidopsis centromeric histone CENH3 occurs mainly during G2 and requires the presence of the histone fold domain. Plant Cell 18, 2443–2451. 10.1105/tpc.106.043174.

90. Dubin, M., Fuchs, J., Gräf, R., Schubert, I., and Nellen, W. (2010). Dynamics of a novel centromeric histone variant CenH3 reveals the evolutionary ancestral timing of centromere biogenesis. Nucleic Acids Res. 38, 7526–7537. 10.1093/nar/gkq664.

91. Lando, D., Endesfelder, U., Berger, H., Subramanian, L., Dunne, P.D., McColl, J., Klenerman, D., Carr, A.M., Sauer, M., Allshire, R.C., et al. (2012). Quantitative single-molecule microscopy reveals that CENP-A(Cnp1) deposition occurs during G2 in fission yeast. Open Biol. 2, 120078. 10.1098/rsob.120078.

92. de Potter, B., Raas, M.W.D., Seidl, M.F., Verrijzer, C.P., and Snel, B. (2023). Uncoupled evolution of the Polycomb system and deep origin of non-canonical PRC1. Commun. Biol. 6, 1144. 10.1038/s42003-023-05501-x.

93. Manni, M., Berkeley, M.R., Seppey, M., Simão, F.A., and Zdobnov, E.M. (2021). BUSCO Update: Novel and Streamlined Workflows along with Broader and Deeper Phylogenetic Coverage for Scoring of Eukaryotic, Prokaryotic, and Viral Genomes. Mol. Biol. Evol. 38, 4647–4654. 10.1093/molbev/msab199.

94. Richter, D.J., Berney, C., Strassert, J.F.H., Poh, Y.-P., Herman, E.K., Muñoz-Gómez, S.A., Wideman, J.G., Burki, F., and de Vargas, C. (2022). EukProt: A database of genome-scale predicted proteins across the diversity of eukaryotes. Peer Community J. 2. 10.24072/pcjournal.173.

95. Eddy, S.R. (2011). Accelerated Profile HMM Searches. PLoS Comput. Biol. 7, e1002195. 10.1371/journal.pcbi.1002195.

96. Wong, T.K.F., Ly-Trong, N., Ren, H., Demotte, P., Baños, H., Roger, A.J., Susko, E., Bielow, C., De Maio, N., Goldman, N., et al. (2026). IQ-TREE 3: phylogenomic inference software using complex evolutionary models. Mol. Biol. Evol. 43, msag117. 10.1093/molbev/msag117.

97. Jumper, J., Evans, R., Pritzel, A., Green, T., Figurnov, M., Ronneberger, O., Tunyasuvunakool, K., Bates, R., Žídek, A., Potapenko, A., et al. (2021). Highly accurate protein structure prediction with AlphaFold. Nature 596, 583–589. 10.1038/s41586-021-03819-2.

98. Abramson, J., Adler, J., Dunger, J., Evans, R., Green, T., Pritzel, A., Ronneberger, O., Willmore, L., Ballard, A.J., Bambrick, J., et al. (2024). Accurate structure prediction of biomolecular interactions with AlphaFold 3. Nature 630, 493–500. 10.1038/s41586-024-07487-w.

99. Lin, Z., Akin, H., Rao, R., Hie, B., Zhu, Z., Lu, W., Smetanin, N., Verkuil, R., Kabeli, O., Shmueli, Y., et al. (2023). Evolutionary-scale prediction of atomic-level protein structure with a language model. Science 379, 1123–1130. 10.1126/science.ade2574.

100. van Kempen, M., Kim, S.S., Tumescheit, C., Mirdita, M., Lee, J., Gilchrist, C.L.M., Söding, J., and Steinegger, M. (2024). Fast and accurate protein structure search with Foldseek. Nat. Biotechnol. 42, 243–246. 10.1038/s41587-023-01773-0.

101. Huerta-Cepas, J., Szklarczyk, D., Heller, D., Hernández-Plaza, A., Forslund, S.K., Cook, H., Mende, D.R., Letunic, I., Rattei, T., Jensen, L.J., et al. (2019). eggNOG 5.0: a hierarchical, functionally and phylogenetically annotated orthology resource based on 5090 organisms and 2502 viruses. Nucleic Acids Res. 47, D309–D314. 10.1093/nar/gky1085.

102. Zimmermann, L., Stephens, A., Nam, S.-Z., Rau, D., Kübler, J., Lozajic, M., Gabler, F., Söding, J., Lupas, A.N., and Alva, V. (2018). A Completely Reimplemented MPI Bioinformatics Toolkit with a New HHpred Server at its Core. J. Mol. Biol. 430, 2237–2243. 10.1016/j.jmb.2017.12.007.

103. Rajković, A., Beracochea, M., Rogers, A.B., Eddy, S.R., Carter, N.P., and Finn, R.D. (2026). HMMER web server: 2026 update. Nucleic Acids Res. 54, W272–W278. 10.1093/nar/gkag373.

104. Potter, S.C., Luciani, A., Eddy, S.R., Park, Y., Lopez, R., and Finn, R.D. (2018). HMMER web server: 2018 update. Nucleic Acids Res. 46, W200–W204. 10.1093/nar/gky448.

105. Mirdita, M., Schütze, K., Moriwaki, Y., Heo, L., Ovchinnikov, S., and Steinegger, M. (2022). ColabFold: making protein folding accessible to all. Nat. Methods 19, 679–682. 10.1038/s41592-022-01488-1.

106. Hopf, T.A., Green, A.G., Schubert, B., Mersmann, S., Schärfe, C.P.I., Ingraham, J.B., Toth-Petroczy, A., Brock, K., Riesselman, A.J., Palmedo, P., et al. (2019). The EVcouplings Python framework for coevolutionary sequence analysis. Bioinformatics 35, 1582–1584. 10.1093/bioinformatics/bty862.

107. Bailey, T.L., Johnson, J., Grant, C.E., and Noble, W.S. (2015). The MEME Suite. Nucleic Acids Res. 43, W39–49. 10.1093/nar/gkv416.

108. Tromer, E., Bade, D., Snel, B., and Kops, G.J.P.L. (2016). Phylogenomics-guided discovery of a novel conserved cassette of short linear motifs in BubR1 essential for the spindle checkpoint. Open Biol. 6, 160315. 10.1098/rsob.160315.

109. Katoh, K., and Standley, D.M. (2013). MAFFT multiple sequence alignment software version 7: improvements in performance and usability. Mol. Biol. Evol. 30, 772–780. 10.1093/molbev/mst010.

110. Letunic, I., and Bork, P. (2024). Interactive Tree of Life (iTOL) v6: recent updates to the phylogenetic tree display and annotation tool. Nucleic Acids Res. 52, W78–W82. 10.1093/nar/gkae268.

111. Meng, E.C., Goddard, T.D., Pettersen, E.F., Couch, G.S., Pearson, Z.J., Morris, J.H., and Ferrin, T.E. (2023). UCSF ChimeraX: Tools for structure building and analysis. Protein Sci. A Publ. Protein Soc. 32, e4792. 10.1002/pro.4792.

112. Wu, J., Raas, M.W.D., Alcaraz, P.S., Vos, H.R., Tromer, E.C., Snel, B., and Kops, G.J.P.L. (2024). A farnesyl-dependent structural role for CENP-E in expansion of the fibrous corona. J. Cell Biol. 223, e202303007. 10.1083/jcb.202303007.

113. McKinley, K.L., Sekulic, N., Guo, L.Y., Tsinman, T., Black, B.E., and Cheeseman, I.M. (2015). The CENP-L-N Complex Forms a Critical Node in an Integrated Meshwork of Interactions at the Centromere-Kinetochore Interface. Mol. Cell 60, 886–898. 10.1016/j.molcel.2015.10.027.

114. Komaki, S., and Schnittger, A. (2017). The Spindle Assembly Checkpoint in Arabidopsis Is Rapidly Shut Off during Severe Stress. Dev. Cell 43, 172–185.e5. 10.1016/j.devcel.2017.09.017.

115. Gehl, C., Waadt, R., Kudla, J., Mendel, R.-R., and Hänsch, R. (2009). New GATEWAY vectors for high throughput analyses of protein-protein interactions by bimolecular fluorescence complementation. Mol. Plant 2, 1051–1058. 10.1093/mp/ssp040.

116. Hothorn, T., Bretz, F., and Westfall, P. (2008). Simultaneous inference in general parametric models. Biom. J. Biom. Z. 50, 346–363. 10.1002/bimj.200810425.

117. Zeileis, A. (2004). Econometric Computing with HC and HAC Covariance Matrix Estimators. J. Stat. Softw. 11, 1–17. 10.18637/jss.v011.i10.

118. Keeling, P.J., and Eglit, Y. (2023). Openly available illustrations as tools to describe eukaryotic microbial diversity. PLoS Biol. 21, e3002395. 10.1371/journal.pbio.3002395.

119. Zhang, Y., and Skolnick, J. (2004). Scoring function for automated assessment of protein structure template quality. Proteins 57, 702–710. 10.1002/prot.20264.

120. Steinegger, M., Meier, M., Mirdita, M., Vöhringer, H., Haunsberger, S.J., and Söding, J. (2019). HH-suite3 for fast remote homology detection and deep protein annotation. BMC Bioinformatics 20, 473. 10.1186/s12859-019-3019-7.

121. Bernabeu, M., Manzano-Morales, S., Marcet-Houben, M., and Gabaldón, T. (2026). Gene ancestries reveal diverse microbial associations during eukaryogenesis. Nature 656, 399–405. 10.1038/s41586-026-10639-9.

122. Lechte, M.A., Riedman, L.A., Porter, S.M., Halverson, G.P., and Whelan, M. (2026). Early fossil eukaryotes were benthic aerobes. Nature 655, 670–675. 10.1038/s41586-026-10533-4.

